# Tau Fibrils Sequester and Stall Proteasomes in a Rescuable State

**DOI:** 10.64898/2026.12.04.771396

**Authors:** Angela Albanese, Manasi M. Natu, Nathaniel Ha, Blake Zaragoza, Marina Fayzullina, Whitaker Cohn, Christopher K. Williams, Shino D. Magaki, Harry V. Vinters, Paul M. Seidler

**Affiliations:** Department of Pharmacology and Pharmaceutical Sciences, University of Southern California Mann School of Pharmacy and Pharmaceutical Sciences, 1985 Zonal Avenue, Los Angeles, CA 90089-9121, USA; Department of Clinical Pharmacy, University of Southern California Mann School of Pharmacy and Pharmaceutical Sciences, 1985 Zonal Avenue, Los Angeles, CA 90089-9121, USA; Department of Pathology and Laboratory Medicine, David Geffen School of Medicine, UCLA, Los Angeles CA 90095; Department of Neurology, David Geffen School of Medicine, UCLA, Los Angeles, CA 90095; Brain Research Institute, David Geffen UCLA School of Medicine, Los Angeles, CA 90095, USA

## Abstract

Fibrillar protein aggregates resist degradation and accumulate in cells, disrupting proteostasis and driving cell death. Proteasomes are first-line degradation machines, yet high aggregate burden impairs degradative capacity and promotes further aggregate accumulation. Our results show that proteasome abundance and fibril burden directly contribute to opposing outcomes. High proteasome abundance drives fibril elimination, while low proteasome abundance and high fibril burden lead to incomplete degradation, fibril fragmentation, and enhanced tau seeding. To understand how proteasomes engage fibrils, contributing to these opposing outcomes, we determined a 2.65 Å CryoEM structure of a model archaeal 20S proteasome complexed with recombinant tau fibrils. Fibrils sequester 20S particles by clogging the peptide entry pore, trapping proteolytic residues in a catalytically primed but functionally impaired conformation. Consistent with pore obstruction, we find that human 26S proteasome activity is preserved by disaggregating AD tau fibrils. These findings establish a mechanistic framework describing the dual effects that proteasomes have on tau fibril accumulation, and identify aggregate-centric targeting as a strategy to enhance proteasome capacity.

## Introduction

Protein degradation is fundamental to cellular homeostasis, and proteasome activity declines with aging and in neurodegenerative disease. The proteasome constitutes the first line of intracellular protein degradation, accounting for 80-90% of total protein turnover. As a central machine in the cellular degradation hierarchy, proteasome activity is essential for maintaining proteomic fidelity. Neurons display selective vulnerability to loss of proteasome function, and pharmacological inhibition of the proteasome promotes protein aggregation, collapse of proteostasis, and neuronal cell death.^1^

Proteasomes exist as multiple assemblies, with compositions varying across cell types and in response to different types of stress. The 20S proteasome forms the proteolytic core, a symmetric barrel onto which one or two 19S regulatory particles can associate to form 26S and 30S proteasomes, respectively. The 19S subunit controls the recognition and processing of ubiquitinated proteins targeted for degradation.^2^ Estimates of proteasome abundance in cells vary, with approximately 50-66% of 20S particles existing as capped assemblies.^3^ This balance can shift in response to stressors such as oxidation, mitochondrial dysfunction, and increased loads of intrinsically disordered proteins and protein aggregates, with capped proteasomes disassembling to increase the pool of free 20S catalytic particles that degrade proteins as part of the cellular stress response.^4,5^ Recent studies suggest that 20S proteasomes play important roles in neuronal proteostasis, with nearly 50% of dendritic 20S particles existing in an uncapped state.^6^ Collectively, this literature positions free 20S as a central proteolytic machine in neuronal proteostasis and stress responses.

A major aspect of proteostasis collapse in Alzheimer’s disease (AD) involves loss of proteasome abundance and function.^7,8^ Transcriptomic measures across disease stages reveal reduced synthesis of constitutive proteasome subunits, indicating that diminished proteasome abundance could be an early tipping point that contributes to pathogenic protein aggregation.^7^ Additionally, the co-purification of 20S and 26S proteasomes with protein aggregates, including tau, indicates that proteasomes become physically sequestered and inhibited by pathological protein aggregates in AD. Correspondingly, aggregated tau co-precipitates with proteasomes in postmortem AD brain tissue, and tau load correlates with the extent to which proteasome function is impaired.^9^

Extending these findings, poly-Gly-Ala fibril aggregates sequester proteasomes, depleting the available cytoplasmic pool and trapping proteasome particles in a stalled substrate-processing state.^10^ Together, these findings suggest a feed-forward relationship in which proteasome capacity becomes depleted through diminished abundance, direct inhibition due to aggregate binding, and sequestration from the available cellular pool.

The relationship between protein aggregation and proteasome activity is complicated by dual effects. On one hand, proteasomes have been reported to fragment fibril aggregates, generating enhanced proteotoxicity.^11^ Yet, inhibiting proteasome function increases aggregate deposition,^12,13^ indicating that endogenous proteasomes suppress protein aggregation, and proteasomes can effectively degrade polyubiquitinated tau including monomeric and aggregated species.^14,15^ Recent studies further establish a protective role for proteasomes, showing that proteasome targeting enhances tau aggregate elimination.

E3 ligases such as TRIM11^16^ and TRIM21^17–19^ enhance proteasome-mediated degradation of fibrillar tau aggregates. Together, these findings suggest proteasome engagement with fibrils can produce opposing outcomes, either productively degrading aggregates or otherwise generating fibril fragments capable of propagating pathology.

How proteasomes effectively degrade fibril aggregates in some studies and yet generate proteotoxic fragments and impaired proteasome activity in others remains enigmatic. This gap highlights an incomplete mechanistic understanding, underscoring the need to define how proteasomes engage fibril aggregates and the conditions that govern whether processing leads to productive degradation or pathological fragmentation and proteasome impairment.

Correspondingly, we determined the 2.65 Å cryo-electron microscopy (CryoEM) structure of an archaeal 20S proteasome bound to tau fibrils as a model to investigate how proteasomes engage, and become impaired by fibrils. Our results show that proteasomes approach fibrils laterally, arresting 20S particles in a catalytically primed but functionally impaired state. Extending these findings to human 26S proteasomes and AD brain-derived tau fibrils revealed a biphasic, dose-dependent relationship in which low proteasome concentrations incompletely degrade and fragment fibrils, enhancing prion-like seeding, whereas high proteasome concentrations effectively eliminate fibrils and their seeding activity. Additionally, disaggregating fibrils alleviated proteasome inhibition. Thus, whether proteasomes promote or eliminate aggregate propagation depends on proteasome abundance, and aggregates can be targeted as a strategy to preserve proteasome capacity.

## Results

### Fibrils sequester proteasomes by templating

To investigate how proteasomes engage and become inhibited by fibrils, we leveraged a model system using recombinant tau fibrils and Thermoplasma acidophilum 20S proteasomes. CryoEM micrographs in Fig. 1 A-E show that fibrils sequester 20S particles by templating and stalling proteasomes in filamentous arrays. Whereas tau fibrils and control 20S proteasomes are randomly distributed across the CryoEM field of view (Fig. 1 A, B, and D), the addition of tau fibrils elicits the formation of filamentous arrays in which 20S particles are positioned side-by-side, as shown in Fig. 1C and E. The side-by-side organization of 20S proteasome particles reflects an edgewise mode of engagement with the tau fibril, with 20S particles oriented orthogonal to the long filament axis. In this geometry, disordered peptides exposed in the tau fuzzy coat that projects from the fibril core are positioned to enter the proteasome from the side of the fibril, such that progressive proteolysis would proceed towards and across the fibril core. Thus, the imaged assembly captures 20S particles positioned to bisect tau fibrils, providing a structural basis for the liberation of shorter fibrillar tau fragments.

**Figure 1.**
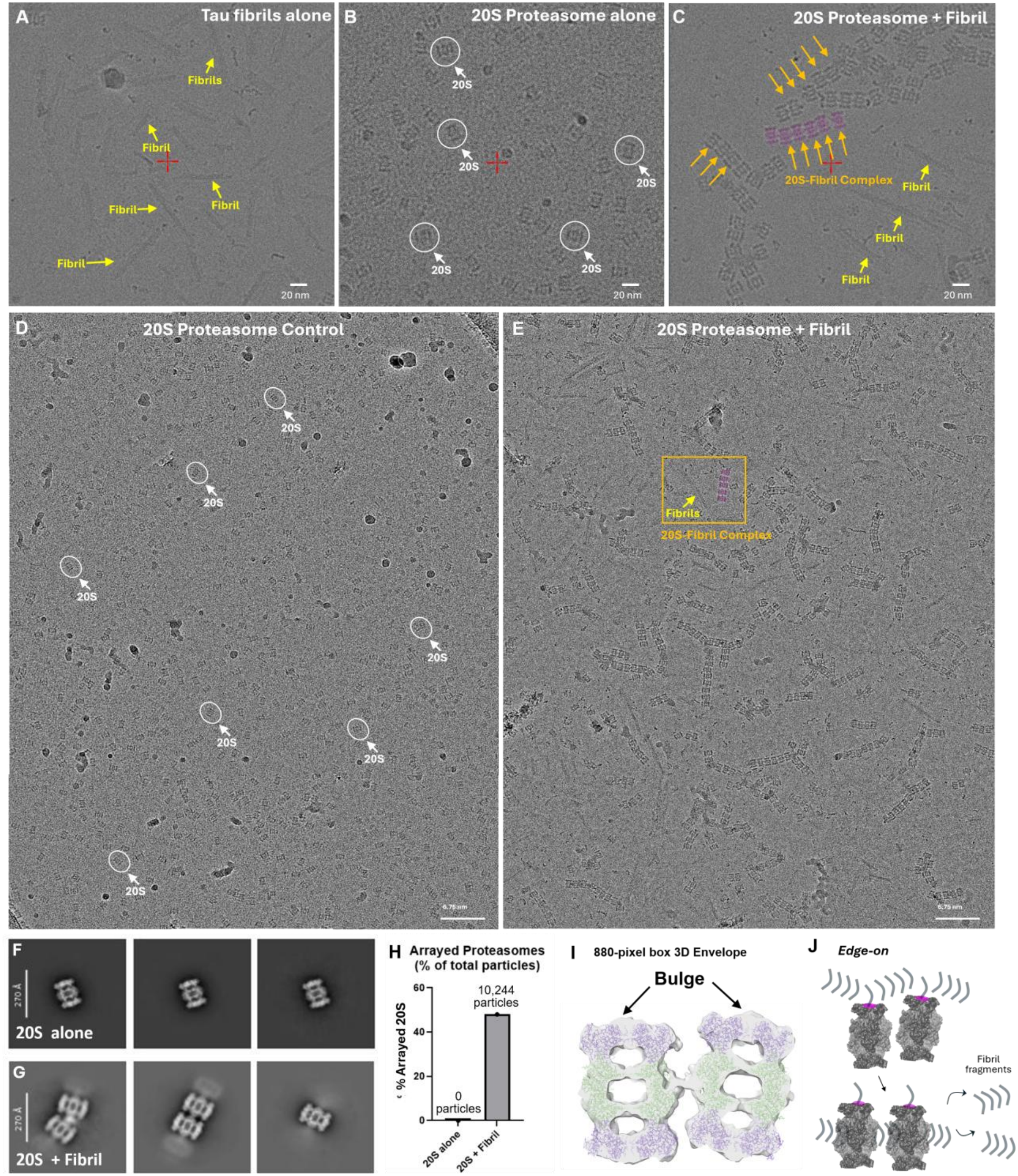
20S proteasomes approach tau fibrils edgewise assembling into filamentous arrays. (A-B) CryoEM images of recombinant tau fibrils alone, A, and 20S proteasome particles alone, B. Yellow arrows indicate tau fibrils, and white circles delineate representative individual 20S particles. (C) CryoEM image of 20S proteasome particles mixed with recombinant tau fibrils. Orange arrows and magenta overlays highlight representative fibrillar 20S particle arrays. (D-E) Montage views from CryoEM images of control 20S proteasome, D, and 20S-tau fibril complex grids, E. (F-G) Representative 2D classes of 20S proteasomes alone, F, and 20S proteasomes incubated with tau fibrils, G, selected using an 880-pixel box size. Control 20S proteasomes appear as isolated particles, whereas 20S proteasomes incubated with tau fibrils classify into arrayed pairs consistent with their adjacent assembly along the tau fibril. (H) Quantification of arrayed 20S proteasomes from 2D classes in the control and 20S-tau fibril datasets. The percentage of total particles assigned to arrayed classes is plotted on the y-axis, with the number of particles in arrayed classes reported above each column. (I) Three-dimensional CryoEM reconstruction of arrayed 20S proteasomes fitted with the atomic model of the 20S proteasome (PDB 3C92). The α- and β-subunits are colored purple and green, respectively. (J) Schematic model of 20S-tau fibril engagement. The 20S proteasome approaches tau fibrils edgewise, positioning exposed peptides from the tau fuzzy coat toward the 20S peptide-entry pore, shown in magenta. Repeated edgewise engagement along the fibril templates 20S particles into the filamentous arrays observed in C and E.

The edge-to-edge orientation of arrayed 20S assemblies templated by fibrils was quantified from CryoEM images. A representative set of 12 images (Fig. 1 D-E) from 50 selected images of control and 20S-tau grids shown in Supplementary Figure 2 reveals abundant side-by-side assemblies of 20S particles in specimens exposed to tau fibrils. By contrast, few 20S particles in control specimens without added tau fibrils exhibited pairing. Across the entire CryoEM dataset, the frequency of paired 20S particles, quantified from 2D classes shown in Fig. 1F-G, reveals that 48% of particles in the 20S-fibril dataset are arrayed compared with 0% in the 20S control dataset (Fig. 1H). Together, these data demonstrate that fibrils extensively template and sequester 20S particles in filamentous arrays.

Data in Supplementary Figure 1 further establish that the 20S particles captured in the CryoEM preparation exhibit impaired proteasome activity. Successive additions of tau fibrils, each followed by a one-hour incubation, resulted in progressive fibril accumulation accompanied by a corresponding decline in proteasome activity. At early timepoints, negative-stain EM and MALDI mass spectrometry showed that tau fibrils were degraded by 20S proteasomes. With increasing fibril exposure, however, proteasome activity declined and intact fibrils progressively accumulated, consistent with previous reports that fibrils inhibit proteasome activity. Because these measurements were obtained from the same specimens used for CryoEM imaging, they establish that the arrayed 20S particles captured for imaging and structure determination were functionally impaired following repeated fibril exposure.

3D reconstructions of the arrayed 20S particles in complex with tau fibrils were obtained by two approaches. The first, lower-resolution reconstruction shown in Fig. 1I was obtained using an 880-pixel box to visualize side-by-side 20S particles sequestered by tau fibrils. Docking atomic models into the 6.98 Å CryoEM density shows that paired 20S particles are oriented orthogonally to the long axis of the filamentous assembly. Because the formation of these arrays is induced by tau fibrils, the 20S geometry supports an edgewise mode of fibril engagement in which the peptide-entry pores of the 20S particles point towards the tau fuzzy coat. The model in Fig. 1J places this observed geometry in the context of the tau fibril, positioning 20S particles to engage tau laterally and bisect the layered protofilaments through proteolysis, as illustrated in Supplementary Movie File 1.

### Structure of the Arrested 20S Proteasome-Fibril Complex

To determine how the proteasome interacts with and is inhibited by tau fibrils, we obtained a higher-resolution reconstruction of the 20S catalytic core by re-extracting 20S particles with a 440-pixel box. The 2.65 Å CryoEM reconstruction in Fig. 2 reveals key molecular features explaining how fibrils physically stall and sequester proteasome particles.

**Figure 2.**
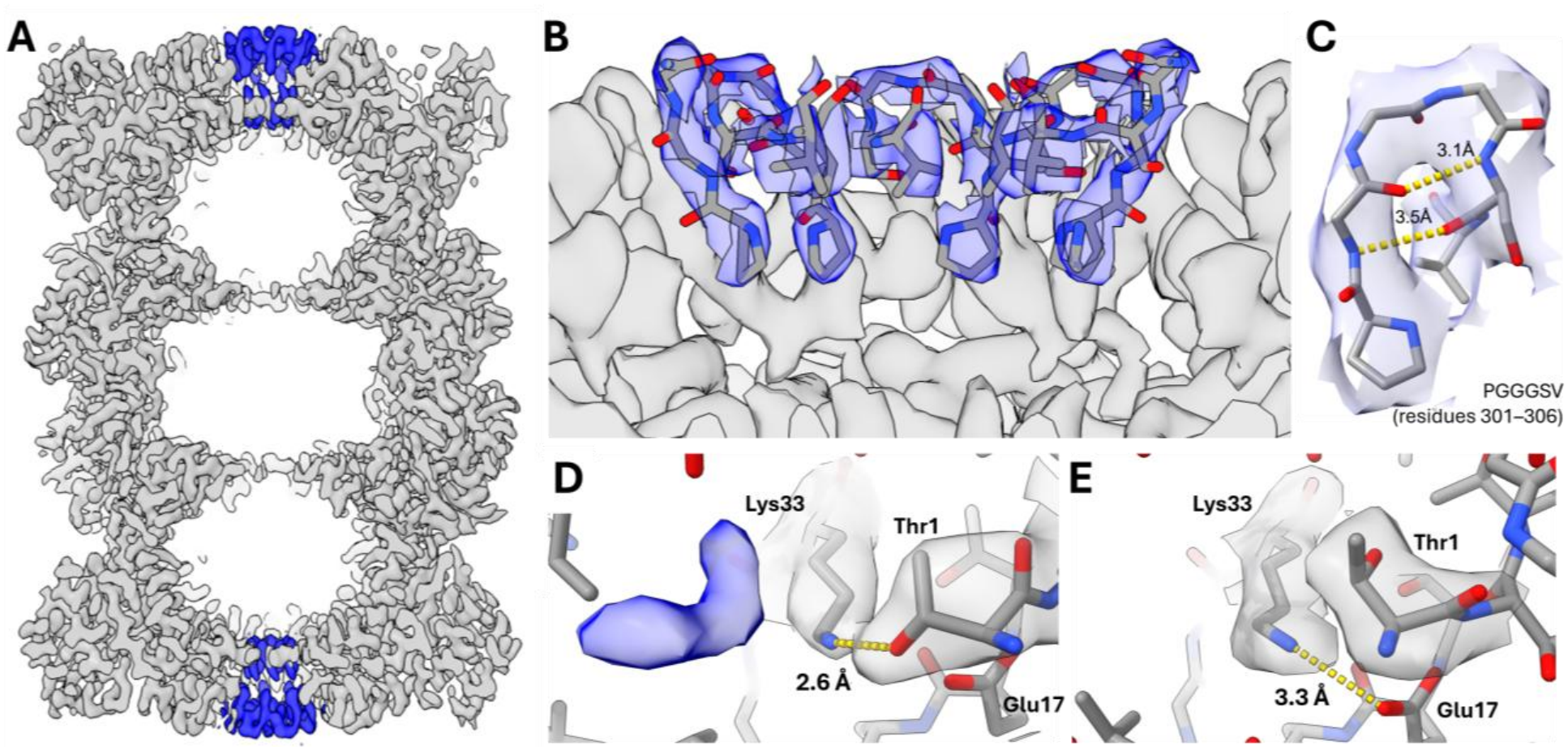
Fibrils clog the 20S pore arresting proteasomes in a catalytically primed conformation. (A) CryoEM density comparing control 20S particles and the 20S-tau complex. The proteolytic core of control particles is colored gray. Extra density in 20S proteasome reconstructions with tau fibrils, attributed to bound tau fibrils, is shown with overlaid blue density. (B) Tau P301-V306 peptide model fit to density, shown in blue, in the pore entryway of the 20S particle. (C) Conformation for a single modeled tau peptide from the fitted 20S-bound conformation. (D and E) CryoEM densities at the 20S proteolytic active site. (D) Lys33 forms a charged hydrogen bond with Thr1 indicating a stalled, active conformation for 20S-tau particles. (E) Lys33 from 20S control particles forms a hydrogen bond with Glu17 similar to prior reported structures.

A pore-clogging density is observed at the tips of 20S particles, obstructing the entryway into the catalytic particle that is responsible for peptide degradation. The pore-clogging density, shown in Fig. 2 B-C, forms a beta-hairpin turn stabilized by two backbone hydrogen bonds at distances of 3.1 and 3.5 Å. A tau peptide corresponding to residues P301-V306 was modeled into this density, placing V306 at the solvent-facing end of the beta-hairpin. V306 is the first residue of the PHF6 motif, VQIVYK, which nucleates the amyloid core in tau fibrils. The pore-clogging density extends to the first residue of the amyloidogenic VQIVYK motif, suggesting that the proximal fibril core restricts further threading of tau into the catalytic chamber, impeding continued substrate transport and proteolysis.

The alpha-subunit of the archaeal 20S model, which forms the peptide-entry pore containing bound tau density in our CryoEM structure, aligns with the corresponding alpha-subunit of a substrate-engaged human 26S proteasome with an RMSD of 1.69 Å.^20^ Consistent with its evolutionary conservation, the model *T. acidophilum* 20S that we used for CryoEM structure determination shares approximately 33.9 to 42.4% and 20.9 to 25.4% sequence identity with the α- and β-subunits of human proteasome (Supplementary Figures 3), which is comprised of seven α- and β-chains each differing in amino acid composition.

Because the model T. acidophilum 20S proteasome contains identical alpha- and beta-subunits, the 2.65 Å reconstruction was refined with imposed sevenfold symmetry, which positions the modeled P301-V306 beta-hairpins in close proximity around the pore. To determine how imposed symmetry influenced the pore-obstructing density, we collected a larger dataset comprising approximately 25,000 images (Supplementary Table 1) and generated a 4.3 Å reconstruction without applying symmetry during data processing. The symmetry-free map in Supplementary Figure 4 reveals that the pore-clogging density is asymmetric and skewed to one side of the entry pore rather than symmetrically distributed around it. The occupied region could encompass approximately three beta-hairpin segments. These findings indicate that tau fibrils engage the 20S pore asymmetrically and that as few as three fibril layers may be sufficient to obstruct peptide entry.

### Proteolytic site changes

In addition to the pore-clogging density that obstructs peptide entry into the catalytic pore of 20S particles, comparing the 20S-tau fibril complex with 20S control particles in Fig. 2D and E reveals marked alterations at the proteolytic active site involving Thr1 of the β subunit and surrounding residues. Thr1 normally initiates nucleophilic attack on peptide substrates entering the proteasome, catalyzing peptide bond cleavage.^21^ In all published proteasome structures surveyed, Lys33 is oriented toward Glu17. By contrast, in the tau-bound 20S proteasome (Fig. 2D), Thr1 shifts by ∼0.7 Å to align directly with Lys33. This conformation primes Lys33 to activate Thr1 for nucleophilic attack. Continuous sidechain density between Lys33 and Thr1, together with a short interatomic distance of 2.6 Å, indicates the formation of a charged hydrogen bond consistent with deprotonated Thr1 O⁻ tightly interacting with Lys33 NH₃⁺. This unusually close contact, absent in the control 20S structure in Fig. 2E, suggests that tau fibrils stall the proteasome in an activated conformation that is catalytically primed for proteolysis.

An additional weaker density, shown in blue in the CryoEM map in Fig. 2D, is visible adjacent to the active-site Thr1 at a lower contour level than the 20S peptide backbone. As shown in Supplementary Figure 5, the orientation of the extra density overlaps with the binding site of the chymotrypsin-like inhibitor Bortezomib bound to the human 20S proteasome.^22^ The overlap with Bortezomib and absence of the density from control 20S reconstructions suggests that tau peptides from fibrils engage the proteolytic site at a low occupancy, potentially contributing to the stalled active conformation.

### Human proteasomes degrade AD tau fibrils with dual dose-dependent outcomes

To investigate how proteasome concentration impacts degradation and possible opposing outcomes associated with fibril fragmentation and seeding amplification, we examined the dose-dependent effects of enriched human 26S proteasomes on purified AD tau fibrils. Prior studies report that fibrils of tau and synuclein are fragmented by proteasomes.^11,23^ Fibril fragmentation is consistent with the edgewise engagement of proteasomes on fibrils observed in our CryoEM studies, but does not establish the extent to which proteasomes can effectively degrade tau fibrils. Therefore, we incubated AD tau fibrils with low and high proteasome concentrations.

Low and high proteasome concentrations of 0.001 and 0.4 µg/mL produced vastly different effects (Fig. 3). Incubating tau fibrils with the higher proteasome dose significantly reduced fibril counts quantified across N = 54 negative-stain EM images. This is evident from a marked drop in the average number of AD tau fibrils per micrograph in Fig. 3A, with virtually no fibrils observed across the image series at the high proteasome dose. Low proteasome doses had an opposing effect, leading to a significant increase in tau fibril fracture.

**Figure 3.**
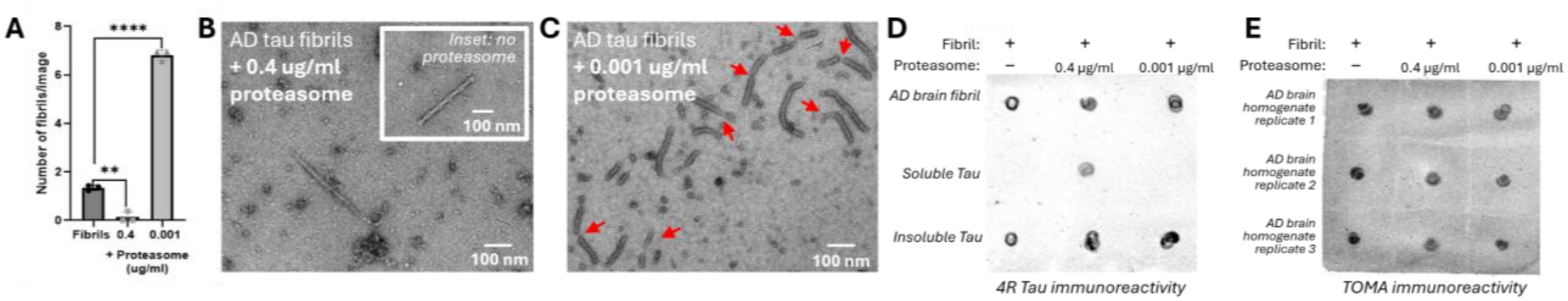
Fibrils are fragmented by proteasomes. (A-C) Negative-stain EM of AD tau fibrils incubated with 26S proteasome at indicated concentration and quantified from N=54 images per replicate. Control sample without proteasome displays one fibril/image on average. Samples with proteasome added at 0.4 µg/ml display fewer fibrils; 0.001 µg/ml display apparent increase in number of fibrils due to fragmenting (red arrows). (D) Immunoblot with 4R tau antibody performed on the same samples from A to assess soluble and insoluble tau. (E) Immunoblot with TOMA antibody to assess tau oligomer as a function of added proteasome. P values: ****: <0.0001 **: 0.0011.

As shown in Fig. 3A and C, negative-stain EM revealed that the low proteasome dose produced a sevenfold increase in the number of apparent fibrils. Inspection of individual micrographs, including the representative image in Fig. 3C, showed that fibrils became highly fragmented after incubation with 0.001 µg/mL proteasome (red arrows mark apparent fracture points). The increase in fibril number in Fig. 3A thus reflects a marked gain in apparent fibrils generated by proteasome-mediated fragmentation of parent fibrils into smaller pieces.

Expanding on the findings from negative-stain EM, immunoblotting data in Fig. 3D and E reinforce the concentration-dependent effects of proteasomes on tau fibril solubilization. Tau immunoblotting in Fig. 3D shows a shift in AD tau from the insoluble to the soluble fraction at high proteasome concentration, consistent with EM data demonstrating elimination of observable fibrils. In contrast, the low proteasome dose had no effect, indicating that fibril fragmentation by proteasomes does not appreciably increase soluble tau. Furthermore, TOMA immunoblotting in Fig. 3E showed no increase in tau oligomer load, indicating that proteasome treatment at low concentrations generates fibril fragments in lieu of oligomers, at least as judged by TOMA for AD tau fibrils. These data are consistent with prior studies demonstrating that proteasomes primarily generate fragmented fibrils rather than liberating oligomeric seeds.^11^ Together, data in Fig. 3 demonstrate that proteasomes exert dual, concentration-dependent effects on fibrils: high concentrations eliminate fibrils, whereas low concentrations fragment them into smaller pieces. These effects are consistent with partial proteolytic processing at low proteasome concentrations and the lateral fibril engagement suggested by the model 20S structure.

### Proteasomes elicit biphasic, concentration-dependent effects on tau seeding

Because proteasomes can exert opposing effects on tau, either fracturing or degrading fibrils depending on concentration, we examined how the same AD tau fibril–proteasome specimens characterized in Fig. 3 influenced tau seeding. AD brain-purified tau fibrils were titrated with 26S proteasome prior to measuring dose-dependent seeding using HEK293 tau biosensor cells expressing the tau microtubule binding repeat, K18, which contains the tau aggregation core. Seeding data in Fig. 4A and B reveal a biphasic, concentration-dependent trend: the addition of proteasome at high concentrations inhibits tau seeding, whereas lower concentrations enhance seeding. The same biphasic effect on seeding has been reported for other molecules that disrupt tau, including protein and small molecule disaggregases.^12,24^

**Figure 4.**
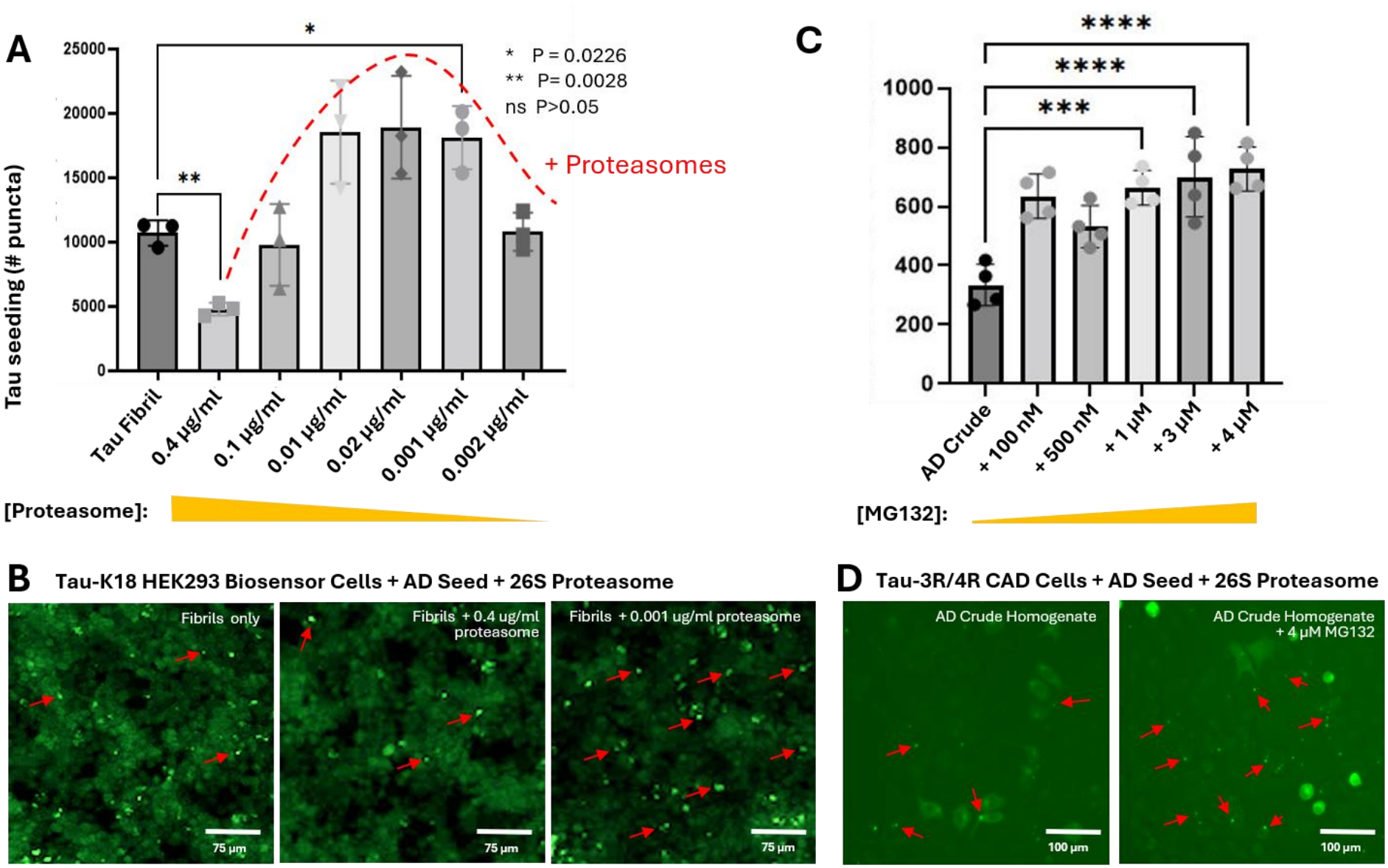
Proteasomes elicit biphasic effects on tau seeding, inhibiting at high doses and catalyzing at low doses. (A) Dose-response curves generated by titrating AD brain-purified tau fibrils with the addition of exogenously enriched 26S human proteasome. Seeding was measured by transfection in K18 tau biosensor cells. (B) Representative images of seeded biosensor cells from A. (C) Seeding by crude AD brain homogenate measured by titrating 4R1N/3R1N-expressing CAD cells with MG132. (D) Representative images of seeded biosensor cells from C.

To determine whether endogenous proteasomes similarly buffer seeding capacity in a neuronal cell model, we leveraged cultured murine dopaminergic cells, CAD (Cath.a-differentiated), stably co-expressing human wildtype 4R1N and 3R1N tau isoforms fused to a YFP reporter. Titrating CAD tau biosensor cells with MG132 proteasome inhibitor produces a dose-dependent increase in tau seeding (Fig. 4C and D), indicating that endogenous proteasome helps suppress seeding that is induced by exogenously added AD tau fibrils. This finding is consistent with several prior studies carried out using HEK293-based tau biosensor cells similarly showing that MG132 titration sensitizes cells to seeding.^12,14,25^ Collectively, these data demonstrate that proteasome concentration and activity are key determinants governing whether proteasome-mediated proteolysis inhibits or potentiates seeding by tau fibrils.

### Site-specific Effects of Proteasomes on AD Tau Fibrils

The extent to which proteasomes degrade peptides within the tau fibril core has not been extensively investigated. We investigated proteasome-mediated proteolysis of AD tau fibrils by western blotting to measure the loss of immunoreactivity of peptide epitopes across both the structured fibril core and the disordered fuzzy coat regions of tau.

The AT8 and 4R tau epitopes, which reside in the disordered fuzzy coat, were highly sensitive to proteasome-mediated degradation. As shown in Fig. 5A, AT8 immunoreactivity was eliminated at every proteasome concentration tested (1-4 μg/mL). Similarly, 4R tau antibody, which recognizes a sequence in the second microtubule-binding domain adjacent to the structured fibril core exhibits a dose-dependent loss of immunoreactivity, and was virtually eliminated at 2 μg/mL proteasome (Fig. 5B). These results show that peptide epitopes in the disordered region of AD tau fibrils are readily degraded by proteasome treatment.

**Figure 5.**
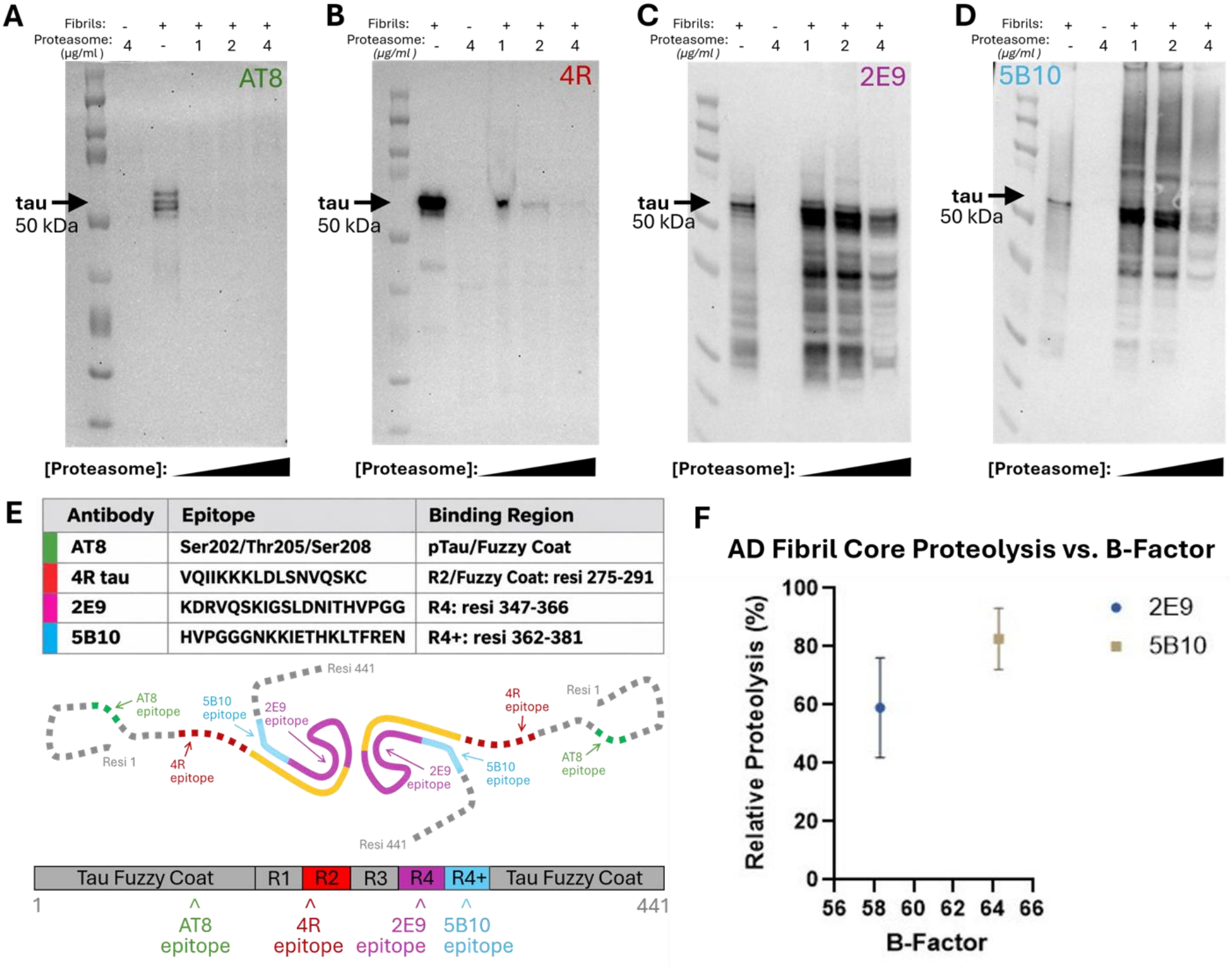
Tau peptides in the fibril core are *partially* degraded by proteasomes. (A-D) AD tau fibrils exposed to increasing concentrations of 26S proteasome were immunoblotted using indicated tau antibodies probing epitopes in the fuzzy coat and fibril core regions. All epitopes were degraded to an extent that correlated with peptide accessibility in the fibril structure. (E) Depicts location of given epitopes in AD tau fibrils (adapted from ref^26^). (F) Relative proteolysis values were calculated by densitometric analysis of triplicate Western blots shown in Supplementary Figure 6, and plotted versus B-factors from the average of the values across residues comprising the epitope targeted by each antibody. B-factor values were obtained from the 6HRE structure (PDB ID: 6HRE). Fuzzy coat antibodies were not included due to the absence of B-factor measurements for these disordered domains.

Tau peptide epitopes in the fibril core are relatively protected from proteolysis, although even these were susceptible to proteasome-mediated degradation to a limited extent. Data in Fig. 5 C-D show that the 2E9 and 5B10 epitopes in the AD tau fibril core were protected at 2 μg/mL proteasome, but showed reductions in immunoreactivity at 4 μg/mL. The 5B10 epitope was moderately more sensitive to 26S proteasome treatment compared to 2E9, consistent with the CryoEM model in Fig. 5E and F showing that the 2E9 epitope is buried more deeply within the AD tau fibril core.

Tau fibril proteolysis by 26S proteasomes, quantified from triplicate western blots measuring 2E9 and 5B10 immunoreactivity shown in Supplementary Figure 6 tracks with the B-factors of the corresponding epitopes from the AD tau PHF structure (Fig. 5F). The 5B10 epitope has a higher average B-factor and correspondingly shows greater proteolysis compared to 2E9, consistent with increased structural flexibility tracking with enhanced susceptibility to proteasome-mediated degradation. These findings demonstrate that human proteasomes can, to some extent, access and degrade tau peptides that are typically considered inaccessible within the structured tau fibril core. The data further indicate that the local structural stability of peptides within the filament core plays a role in governing susceptibility to proteasome-mediated degradation.

### Human 26S proteasome activity is preserved by fibril disaggregation

While our biochemical data show that proteasomes can degrade fibril aggregates to varying extents depending on proteasome concentration and fibril structure, tau fibrils reciprocally impair proteasome activity.^7,9,13^ We therefore measured caspase-, trypsin-, and chymotrypsin-like proteasome activities using fluorogenic peptide substrates. Consistent with prior reports,^27^ tau fibrils purified from AD brain tissue inhibited all three proteolytic activities (Fig. 6A). Tau fibril-mediated inhibition was dose-dependent (Fig. 6B), and proteasome activity did not recover even after six days (Fig. 6C). Proteasome inhibition also depended on aggregate structure, since fibrillar aggregates of bovine serum albumin (BSA) generated by heat-induced aggregation did not impair proteasome function (Supplementary Figure 7).

**Figure 6.**
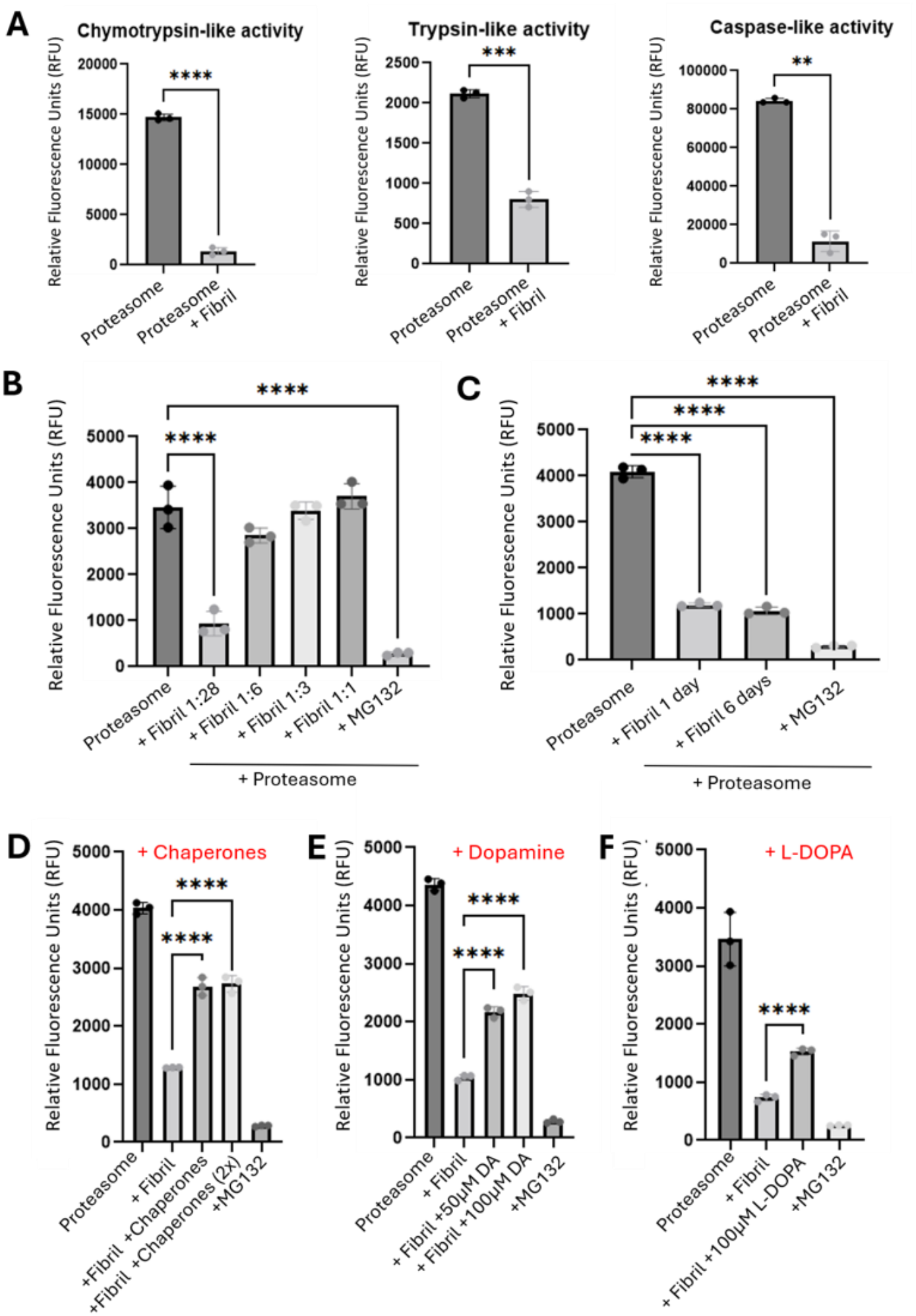
Proteasome activity is impaired by tau fibrils and is preserved by disaggregases. (A) Proteasome activity assays measuring chymotrypsin-like, trypsin-like, and caspase-like activities using fluorogenic peptide substrates that emit fluorescence upon cleavage. (B) AD tau fibrils inhibit 26S proteasome activity in a dose-dependent manner. Molar ratios are reported as fibril:proteasome, with activity shown for the chymotrypsin-like peptide substrate. (C) Impaired proteasome activity does not recover over time. (D-F) Proteasome activity assays with increasing doses of different disaggregases, as indicated. Each disaggregase reduces the extent to which AD tau fibrils inhibit proteasome activity. MG132 (5 uM) was included as a control to validate assay specificity.

Since structural data obtained using the model 20S proteasome indicate that one mechanism by which fibrils inhibit proteasomes is obstructing peptide entry into the catalytic particle, we investigated whether known disaggregases could preserve the activity of proteasomes that are exposed to tau fibrils. We anticipated that by disrupting fibril structure, disaggregation would alleviate the inhibitory effects of fibrils on proteasome activity.

We tested this hypothesis using two distinct classes of biomolecules known to disaggregate tau fibrils. As shown in Fig. 6D, pre-treating AD tau fibrils with the macromolecular chaperones Hsc70 and DNAJB1 alleviated fibril-mediated proteasome inhibition, consistent with the established disaggregation activity of these chaperones.^28^ Independently, dopamine and L-DOPA, small molecules with tau disaggregation activity^24^, similarly preserved human 26S proteasome activity in the presence of AD tau fibrils (Fig. 6 E-F). Control experiments in Supplementary Fig. 8 show that Hsc70 and DNAJB1 exert marginal effects on proteasome activity on their own, and neither dopamine nor L-DOPA affected proteasome activity under the same conditions. Together, these findings provide convergent functional evidence connecting our structural model to AD-derived tau and human proteasomes by demonstrating that disrupting fibril structure alleviates fibril-mediated inhibition, thereby preserving human proteasome activity.

## Discussion

Our studies reveal a mechanism by which tau fibrils impair proteasome activity both through physical sequestration and by obstructing peptide entry into the proteolytic chamber. CryoEM studies using a model system of archaeal 20S proteasomes and recombinant tau fibrils capture the details of this interaction at high resolution, showing proteasomes stalled at the fibril core in a catalytically primed but functionally impaired state. Biochemical studies using human 26S proteasomes extend these findings by showing that disaggregation alleviates proteasome inhibition by AD tau fibrils. Together, these findings establish a structural basis for fibril-mediated proteasome impairment and demonstrate that disrupting fibril structure can preserve proteasome activity.

In the context of broader research in the field, we anticipate the mechanism captured by our CryoEM data represents one of several mechanisms contributing to proteasome dysfunction in AD. Beyond physical obstruction of peptide entry and sequestration of proteasome particles by fibrils, proteasome dysfunction in AD has been associated with diminished proteasome abundance and intrinsic alterations in proteasome composition and activity.^7^ Transcriptomic and proteomic studies identify reduced proteasome synthesis and abundance across disease stage, and biochemical analyses in the same study indicated that proteasome particles become functionally altered in AD. Together, these findings suggest that declining proteasome capacity arises through multiple, potentially reinforcing mechanisms involving reduced abundance and intrinsic impairment, alongside physical inhibition and sequestration by pathological aggregates.

Our CryoEM studies provide a structural basis for the latter mechanisms. Diminished peptide loading into the catalytic chamber is a direct mechanism by which fibrils impair proteasome activity through physical obstruction, while fibril-mediated sequestration additionally depletes proteasome particles from the available pool. The 20S catalytic core is moderately conserved between archaea and humans at both the structural and sequence levels. Despite this similarity, the precise atomic contacts underlying the stalled assembly captured using our archaeal 20S model likely differs given that human proteasomes possess known subunit heterogeneity in both the 20S and 26S particles and engage tau through a combination of degrons and ubiquitination^29^. Evidence also suggests that different aggregate structures, such as oligomers, may also display differing modes of proteasome binding and inhibition.^30^

The extent to which chronic fibril-mediated sequestration and stalling contribute to subsequent changes in proteasome assembly, including chemical modification and stability, remains unresolved by our current study. One possibility is that the complex captured by our CryoEM model represents an acute mechanism in which functional proteasomes become sequestered and stalled by high fibril load, potentially enabling subsequent alterations in proteasome assembly or chemical modification that contribute to persistent, fibril-independent loss of proteasome activity.

Reduced proteasome abundance may have particularly important consequences in light of the biphasic effects observed here. Transcriptomic and proteomic analyses identify diminished proteasome abundance as an early feature across AD disease stages. Our biochemical studies using enriched human 26S proteasomes and AD tau fibrils reveal a potential consequence of this loss: proteasome concentration determines whether fibril processing results in aggregate elimination, or fragmentation associated with enhanced prion-like seeding. At high proteasome concentrations, AD tau fibrils are solubilized and degraded to the extent that seeding activity is suppressed. At low concentrations, incomplete degradation instead fractures fibrils and increases seeding activity. Thus, diminished proteasome abundance not only reduces aggregate clearance, it also shifts proteasome-mediated processing towards fibril fragmentation and enhanced seeding.

The functional consequences of proteasome abundance and the structural mechanism captured by CryoEM can be integrated into the model shown in Fig. 7 and Supplementary Movie File 1, illustrating how the proteasome can either contribute to or oppose protein aggregation depending on proteolytic capacity. Proteasome particles approach fibrils edgewise, threading disordered fuzzy-coat peptides into the 20S catalytic chamber before stalling at the structured fibril core. With insufficient proteasome capacity, limited proteolysis bisects fibrils without completing their degradation, liberating fragments with enhanced seeding activity. Given sufficient proteasome capacity, successive rounds of proteasome engagement and proteolysis eliminate fibrils and suppress seeding. Fibril load and fibril-mediated sequestration may further determine this balance by reducing the pool of proteasomes available for subsequent rounds of degradation.

**Figure 7.**
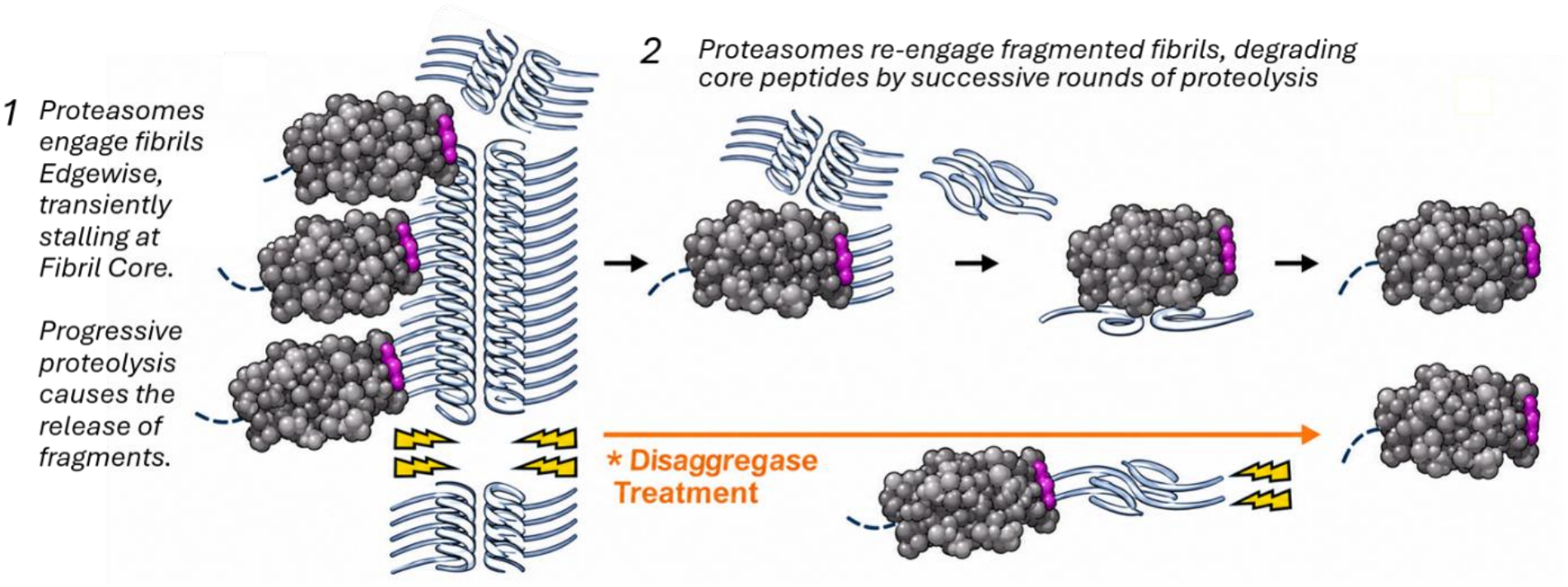
Models of 20S proteasome engagement with tau fibrils. Step 1: Proteasome particles approach fibrils ‘edge-on’, threading disordered “fuzzy coat” peptides into the 20S catalytic chamber through the narrow ∼20 Å pore. 20S particles stall at the fibril core, inhibiting proteolysis and sequestering proteasomes in synchronous, side-by-side arrays. Step 2: Progressing proteasome particles bisect layered protofilaments, liberating fibril fragments. Successive rounds of 20S engagement and proteolysis eliminate fibril fragments. Lightning bolts: Disaggregase treatment disrupts the extensive fibril structure responsible for proteasome impairment, preserving proteasome activity.

The structural features of amyloid peptides that impair proteasome activity provide further insight into the basis for proteasome stalling. The tau peptide captured within the 20S pore adopts a β-hairpin conformation, creating a kink near the amyloidogenic segment. We propose that the adjacent VQIVYK steric-zipper core restricts further peptide threading, stalling proteolysis while the proteasome remains catalytically primed. Furthermore, the glycine-rich β-hairpin tau peptide that clogs the 20S proteasome pore resembles the poly-GA aggregate sequence that stalls and sequesters proteasomes in amyotrophic lateral sclerosis and frontotemporal dementia.^10^ Together, these observations suggest that the combination of low-complexity peptide sequences and amyloid fibril architecture may arrest proteasomes when fibril-core packing limits continued peptide translocation into the 20S proteolytic chamber.

Collectively, our study provides a framework for understanding how proteasome capacity governs the opposing outcomes of fibril fragmentation and elimination. The stalled but catalytically primed state of fibril-bound 20S proteasomes identified in our CryoEM structure suggests that fibril-mediated proteasome impairment may be reversible, at least at the stage of inhibition imaged here. Consistent with this possibility, disaggregation of AD-derived tau fibrils preserves human proteasome activity. These findings suggest a strategy for preserving proteasome capacity by targeting fibrillar aggregate structures that are responsible for proteasome inhibition and sequestration.

## Acknowledgements

We thank the National Institutes of Health for funding under project numbers R35GM160152-01. We thank the University of Southern California Core Center of Excellence in Nano Imaging (CNI) and Htet Khant for their crucial support in electron microscopy infrastructure and knowledge, and the Center for Advanced Research Computing (CARC) for computing resources that contributed to the research reported here. Mass spectrometry analyses for this project were performed on instruments in the USC Mann Multi-Omics Mass Spectrometry Core. K18 tau biosensor cell lines for these studies were obtained from Marc Diamond, for which we are grateful. DNAJB1 and HSC70 plasmids were received as a gift from Ansgar Siemer’s lab at USC Zilkha Neurogenetic Institute. Funding for this work was provided by laboratory startup funds from the University of Southern California Mann School of Pharmacy.

## Author Contributions

AA conducted EM work. AA assisted MN, NA, BZ tau seeding and proteasome activity assays. MF generated the CAD 4R1N/3R1N stable cell line. CKW, SDM and HVV provided support for neuropathology expertise and tissue preparation. WC conducted mass spectrometry studies. PMS oversaw experimental and computational work and drafted the manuscript.

## Declaration of interests

The authors declare no competing interests.

## Methods

### Preparation of crude and purified brain-derived tau fibrils

Human autopsy samples were obtained by the UCLA Pathology Department according to HHS regulations from patients consenting to autopsy. Brain tissue sections of 0.2-0.3g were used for fibril preparation. For seeding assays using crude brain homogenates, tissues were prepared as described previously.^31^ Briefly, tissue was homogenized using a Polytron in 10 mL of sucrose buffer (0.8 M NaCl, 10% sucrose, 10 mM Tris-HCl, pH 7.4) supplemented with 1 mM EGTA. Brain homogenates were flash frozen in liquid nitrogen and stored at −80 °C for tau biosensor cell seeding assays. To obtain purified tau fibrils, crude homogenates were further purified by centrifugation at 20,100 x g for 20 minutes at 4 °C. Then 1% sarkosyl was added to the supernatants and incubated for 60 minutes with shaking. The samples were spun at 95,000 rpm for 60 mins. Ultra-pellets were resuspended in a quarter volume of sucrose buffer supplemented with 5 mM EDTA and 1 mM EGTA and centrifuged at 20,100 x g for 30 min at 4 °C. The supernatants were spun at 95,000 rpm for 60 min at 4 °C, and the resulting pellet containing fibrils was resuspended in 250 µL 20 mM Tris-HCl pH 7.4, 100 mM NaCl. Concentrations of phosphorylated tau were determined using the commercial Tau (Phospho) [pT181] Human ELISA Kit (Thermo Fisher Scientific, cat. number KHO0631).

### Preparation of mammalian 26S and 20S proteasomes

Mammalian 26S and 20S proteasomes were enriched from HEK293 through differential centrifugation.^32^ Briefly, HEK293 cells were grown in T175 flasks, washed with 10 mL DPBS (VWR, cat. number 10128-738) and pelleted by centrifugation at 350 x g for 5 minutes. Cells were resuspended in 0.4 mL of cell lysis buffer (25 mM HEPES (pH 7.4), 1X protease inhibitors cocktail (Roche, cat. number 78438), 10% glycerol, 1 mM ATP-Na (pH7.4), 5 mM MgCl2). Cells were lysed by sonication with 8 rounds of pulsing, 10 sec with an amplitude of 12, interluded by 50 seconds resting on ice. Centrifugations were performed as follows: 10,000 x g for 10 minutes, 100,000 x g for 30 minutes of the resulting supernatants, 150,000 x g for 1 hour of the resulting supernatants. Finally proteasome pellets were resuspended in wash buffer (same as the cell lysis buffer without protease inhibitors), and sonicated with 8 rounds of pulsing for 10 sec at amplitude 12 on with 50 seconds resting on ice. 20S proteasome concentration was then measured using a commercial ELISA kit (Enzo Life Sciences, cat. BML-PW0575) prior to experimental assays. Proteasome was stored at 4°C for subsequent use.

### 20S proteasomes protein expression and purification

20S proteasomes were purified from recombinant wild-type Thermoplasma acidophilum 20S core particles expressed and purified using the pRSF-T20S plasmid obtained from addgene (plasmid #110805) according to published protocols^33^. Briefly, the pRSF-T20S plasmid was transformed into Rosetta (DE3) E. coli. Cultures were grown in LB broth at 37 °C, and protein expression was induced with 0.5 mM IPTG when the cell density reached an OD_600_ of 0.6-1.0. Cells were harvested 3 h later and the bacterial pellet was lysed in 30 mL of lysis buffer containing 100mM sodium chloride, 50mM sodium phosphate, 10% glycerol, 5mM ATP, 1mM DTT, 5mM magnesium chloride, 1x protease inhibitor cocktail, 0.5% NP-40, 20mM imidazole. Cells were lysed by sonication for 30 mins at 50% (25s on, 40s off). The lysates were centrifuged at 8,000 rpm for 15 min to remove cell debris and the supernatants were incubated with Ni-NTA Superflow resin (Qiagen, RSQ001.2) overnight at 4 °C, after equilibrating the column. The beads were washed with 100 mL of lysis buffer and then 20S proteasomes were eluted on ice with 30 mL of elution buffer (50 mM Tris-HCl, 10% glycerol, 500mM imidazole). Purification was confirmed by transmission electron microscopy and fluorescence-based activity assays. Purified 20S proteasomes were stored at 4 °C.

### Recombinant tau protein expression, purification, and fibril formation

Human tau K18+ was expressed and purified as previously described.^34^ Tau plasmid was transformed into BL21(DE3) E. coli and hK18+ monomer was expressed and purified via ion exchange chromatography using an AKTA explorer FPLC. Recombinant tau monomer (100 µM) was then incubated with heparin (225 ug/mL) and DTT (1 mM) in PBS buffer overnight at 350 rpm and 37 °C. Tau fibril formation was confirmed via transmission electron microscopy and ThT readout. Recombinant tau fibrils were stored at −80 °C for further use.

### Stable cell line construction and seeding assay

Prior to plasmid transduction, mouse CAD cells were maintained in a T25 flask containing Dulbecco’s Modified Eagle Medium/Nutrient Mixture F-12 (DMEM/F-12) (Life Technologies, cat. 11320033) supplemented with 8% fetal bovine serum (FBS) (Life Technologies, cat. A3160401), 1% antibiotic/antimycotic (Life Technologies, cat. 15240062), and 1% GlutaMAX (Life Technologies, cat. 35050061). For stable transfection procedure, a 100-uL cell suspension was plated into a 96-well plate. Upon reaching confluency, the cells were transfected with 4R1N-eYFP/3R1N dual tau plasmid via Lipofectamine 3000 mediated transfection. Geneticin (G418 Sulfate) antibiotic was added to the culture media 2 days post transfection to achieve stable expression. The cells were subsequently detached and transferred to a T25 flask for further amplification. YFP-positive cells were sorted via FACSAria Fusion Cell Sorter into low- and high-expressing cells. For seeding assays with CAD 4R1N-eYFP/3R1N, 100 ul of cells were plated in 96-well plates. After 15-18 hours, crude AD brain homogenates (as indicated in figure legends) were diluted in OptiMEM (Thermo Fisher Scientific, cat. 31985062) and incubated for 15-18 hours at 4 °C with MG132 at specific concentrations. Samples were sonicated in a Qsonica Q700 cup horn water bath for 3 minutes at 40% power and incubated with Lipofectamine 2000 (Thermo Fisher Scientific, cat. 11668019), which was diluted in OptiMEM in a 1:20 ratio and left to incubate at room temperature for 20 min. Then, 10ul of each sample was added in triplicates to 100 ul of tau biosensor cells in the 96-well plate. After three days, wells in the 96-well plate were imaged using a Keyence Bz-x810 microscope at 10x. The number of puncta per well was quantified using Python. The resulting numbers of puncta were normalized to cell confluence for each well and plots generated in GraphPad Prism, where statistical analysis was performed.

### Seeding assays in tau biosensor cells

Seeding assays were performed with HEK293T cells expressing tau-K18 P301S-YFP^35^, obtained as a gift from Marc Diamond’s laboratory. Cells were maintained in Dulbecco’s Modified Eagle Medium (DMEM) (Thermo Fisher Scientific, cat. number 11965092) supplemented with 10% (vol/vol) Fetal Bovine Serum (FBS) (Thermo Fisher Scientific, cat. 16000044), 1% Anti-anti 100X (Thermo Fisher Scientific, cat. 15240062) and 1% GlutaMAX (Thermo Fisher Scientific, cat. 35050061) at 37 °C in a humidified incubator with 5% CO2. For seeding assay, 100 ul of cells were plated in 96-well plates. After 15-18 hours, purified AD tau fibrils or crude AD brain homogenates (as indicated in figure legends) were diluted in OptiMEM (Thermo Fisher Scientific, cat. 31985062) and incubated for 15-18 hours at 4 °C with proteasomes and/or MG132 at specific concentrations. Samples were sonicated in a Qsonica Q700 cup horn water bath for 3 minutes at 40% power and incubated with Lipofectamine 2000 (Thermo Fisher Scientific, cat. 11668019), which was diluted in OptiMEM in a 1:20 ratio and left to incubate at room temperature for 20 min. Then, 10ul of each sample was added in triplicates to 100 ul of tau biosensor cells in the 96-well plate. After three days, wells in the 96-well plate were imaged using a BioTek Cytation 5 with a GFP channel and a 3×2 montage mode. The resulting images were stitched, pre-processed and deconvoluted for better image quality. The number of puncta per well was quantified using ImageJ^36^ scripts as described previously.^37^ The resulting numbers of puncta were normalized to cell confluence for each well and plots generated in GraphPad Prism, where statistical analysis was performed.

### Proteasome activity assays

For assays measuring effects of AD tau fibrils on proteasome activity, AD brain purified tau fibrils at 1.3, 2.7, 5.4, or 27.2 nM were combined with proteasome (0.96 nM) and wash buffer (25 mM HEPES-Na, 10% (v/v) glycerol, 5 mM MgCl2, 1 mM ATP), then incubated at 4°C for 22–26 hours unless otherwise indicated. Wash buffer was added to reach a total volume of 20 µL. Fluorogenic proteasome substrates: Suc-LLVY-AMC (chymotrypsin-like), Ac-RLR-AMC (trypsin-like), and Ac-Nle-Pro-Nle-Asp-AMC (caspase-like) were used at (250 µM, cat. HY-P1002) as indicated in figures and legends, and proteasome activity reactions were incubated at 37 °C for 45 minutes. Fluorescence (Suc-LLVY-AMC : excitation 380 nm, emission 460 nm; Ac-RLR-AMC: excitation 380 nm, emission 450 nm; Ac-Nle-Pro-Nle-Asp-AMC: excitation 350 nm, emission 450 nm) was measured in a 384-well plate using a Biotek Synergy H1 microplate reader. Proteasome activity was determined from the endpoint measurement.

For assays with chemical disaggregases, AD tau fibrils (2.5 nM) were incubated with dopamine chloride (cat. H8502-5G) or L-DOPA (cat. PHR1271-500MG) at 50–100 µM concentrations at room temperature for 24 hours. For assays involving protein chaperones, AD tau fibrils (0.67 nM) were incubated with DNAJB1 (1.1 nM), HSC70 (2.4 nM), ATP (2.5 mM, cat. A2383-1G), and disaggregation buffer (50 mM Hepes-KOH, 50 mM KCl, 5 mM MgCl2, 2 mM DTT) as described by Nachman et al., at 30°C for 25 hours. Proteasome (0.833 nM) and wash buffer were then added to all conditions, and reactions were incubated at 4°C for 22–26 hours. Fluorescence (excitation 380 nm, emission 460 nm) was measured in a 384-well plate using a Biotek Synergy H1 microplate reader. Proteasome activity was determined from the endpoint measurement.

For both assays, purified AD tau fibrils were heated at 90 °C for 20 minutes prior to incubation with proteasomes or disaggregases in order to inactivate any endogenous human proteasome that co-purifies with AD tau fibrils.

### Molecular chaperones purification

DNAJB1 and HSC70 were expressed and purified following previously published methods.^38^ Briefly, a His-SUMO–tagged DNAJB1 and HSC70 were each expressed in E. coli BL21(DE3) cells, induced with 1 mM IPTG at OD_600_ 0.6–0.8, and cultured at 20 °C for 20 h. Cells were harvested, lysed by sonication, and clarified by centrifugation. The supernatant was incubated with His60 Ni Superflow resin for 1h at 4°C (Takara Bio, Cat. number 635660), followed by sequential high- and low-salt washes, and elution with 300 mM imidazole. The His-SUMO tag was removed via Ulp1 protease cleavage during dialysis, and the mixture was passed over a second His60 Ni Superflow column to separate the cleaved chaperone, which was collected in the flowthrough. SDS-page was performed to confirm protein purification. Chaperone concentrations were measured using a NanoDrop Microvolume UV-Vis Spectrophotometer and stored at −80°C.

### Negative stain grid preparation and quantitative electron microscopy (qEM)

Negatively stained EM grids were prepared by applying 6 ul of sample onto a formvar/carbon-coated copper grid (400 mesh) for 3 minutes. Excess sample was quickly removed using filter paper, ensuring the grid did not dry, followed by staining with 1% uranyl acetate for 2 minutes. Negatively stained grids were imaged using a JEOL JEM-2100 electron microscope at a magnification of 12,000.

For quantitative electron microscopy (qEM), negative-stain EM grids of each sample were screened at a magnification of ×12,000. Fibrils were counted from collections of 54 micrographs for each experimental condition, including purified fibrils alone and pre-incubated with either 0.4 ug/ml or 0.001 ug/ml of proteasomes for 15 hours at 4 °C.

### Western blot analysis

AD tau fibrils (4.8 µg/ml) were incubated with proteasomes at three concentrations (1, 2, and 4 µg/ml) for 18 h at 4 °C. Samples were separated on 4–12% bis-tris polyacrylamide gels (Invitrogen) in running buffer (Invitrogen) and transferred to nitrocellulose membranes using iBlot 2 NC Regular Stacks (Invitrogen). Membranes were blocked for 1 h in 3% BSA in TBST (TBS, 0.1% Tween-20) and then incubated overnight (18 h, 4 °C) with the following primary antibodies diluted in 3% BSA/TBST: 4R-tau (Millipore 05–804, 1:10,000), phospho-tau (Ser202/Thr205, AT8; Invitrogen MN1020, 1:1,000), 2E9 (antibodies.com A85416, 1:10,000), and 5B10 (antibodies.com A85415, 1:10,000). After washing, membranes were probed with HRP-conjugated anti-mouse secondary antibody (Cell Signaling 7074, 1:3,000). Detection was performed using ECL substrate (ThermoFisher Scientific), and blots were imaged on an iBright FL 1000 Gel/Cell Imager (Invitrogen).

### Dot blot analysis

AD tau fibrils (4.8 µg/ml) were incubated with proteasomes at two concentrations (0.4 and 0.001 µg/ml) and ATP (2.5 mM; Sigma A2383-1G) in wash buffer (25 mM HEPES, pH 7.4; 10% glycerol; 1 mM ATP-Na, pH 7.4; 5 mM MgCl₂) for 18 h at 4 °C. Samples were diluted 5-fold and centrifuged in an airfuge at 27 psi for 1.5 h. The resulting pellets were resuspended in wash buffer, and pre-centrifugation, supernatant, and pellet fractions from each condition were blotted onto nitrocellulose membranes. Membranes were blocked in 5% BSA/TBST (TBS, 0.1% Tween-20) and incubated with shaking for 20 h at 4 °C with 4R-tau antibody (Millipore 05–804; 1:10,000) and anti-tau oligomeric antibody clone TOMA-1 (Sigma MABN819; 1:1,000), both diluted in 5% BSA/TBST. After washing, membranes were probed with HRP-conjugated anti-mouse secondary antibody (Cell Signaling 7074; 1:3,000) for 1 h at room temperature with shaking. Detection was performed using ECL substrate (ThermoFisher Scientific), and blots were imaged on an iBright FL 1000 Gel/Cell Imager (Invitrogen).

### BSA fibrilization

BSA was fibrilized according to previously published methods.^39^ Albumin, Bovine Fraction V (Research Products International, CAS No. 9048-46-8) was incubated at a concentration of 2.5 mg/mL for 0 h, 2 h, or 2 d at 70 °C. Fibril formation was confirmed by TEM and proteasome activity assays were performed by matching BSA fibril concentration with tau fibrils from the previous experiments.

### Preparation of 20S-tau complex

20S proteasomes (0.6 µg/µl) were incubated with recombinant tau K18+ fibrils (0.09 µg/ml) at 37 °C for 5 h. At each hourly timepoint, an additional 0.236 µg of fibrils was added to the reaction. Following the final (5th) hour/addition, the complex was flash-frozen and subsequently used for CryoEM data collection.

### Cryo-electron microscopy sample preparation

A volume of 3 µl of purified 20S proteasomes or 20S complex with tau fibrils was applied to Quantifoil R1.2/1.3 300-mesh Au grids that had been glow-discharged at 20 mA for 30 s using a PELCO easiGlo system (Ted Pella). Grids were blotted at 4 °C for either 6 sec or 4 sec under 100% humidity with a blot force of 2 or –2, respectively, using a Mark IV Vitrobot (Thermo Fisher Scientific), and then plunge-frozen in liquid ethane.

CryoEM data for the 20S–tau complexes were collected on a Thermo Glacios microscope (Thermo Fisher Scientific) operated at 200 kV, with a nominal magnification of 190,000× (pixel size 0.73 Å) and a total electron dose of 50 e⁻/Å^2^, using a Falcon4 direct electron detector. Data acquisition was automated using EPU (Thermo Fisher Scientific) with a defocus range of –0.8 to –1.8 μm. Detailed data collection parameters are provided in Supplementary Table 1.

### CryoEM data processing

Data processing was performed in cryoSPARC (v4.7.1). Multi-frame movies were aligned and motion-corrected using MotionCor2.^40^ Subsequently, CTF parameters were estimated with Patch CTF estimation (default settings), and micrographs with CTF fits worse than 4 Å were excluded. Initial particle picking was carried out manually on a curated subset of micrographs, followed by 2D classification to generate low-resolution reconstructions. These were used as templates for automated picking with Template Picker. All particles were manually inspected and extracted using the box sizes indicated in the text, and in the case of the 440-pixel box size Fourier cropped to 110 pixels (bin = 4; pixel size = 2.588 Å). 2D classification was performed to filter particles, and the remaining were re-extracted. Particles were subjected to ab-initio reconstruction and homogeneous refinements using a D7 symmetry, followed by local and global CTF refinement and reference motion correction. The global resolution was calculated using a gold-standard Fourier Shell Correlation (GSFSC) criterion of 0.143. For the 20S control dataset, 128,895 particles were extracted from 4,518 curated micrographs and refined to 80,788 particles after 2D classification. Ab-initio reconstruction and homogeneous refinement (D7 symmetry) were followed by local and global CTF refinement and reference motion correction, yielding a 2.74 Å resolution map. For the 20S–tau dataset, 40,189 particles were extracted from 5,877 curated micrographs and refined to 17,724 particles after 2D classification. Ab-initio reconstruction and homogeneous refinement (D7 symmetry), followed by local/global CTF refinement and reference motion correction, resulted in a 2.65 Å resolution map.

### Model building and refinement

The atomic model of the 20S–tau complex was generated using the T. acidophilum 20S proteasome with a closed gate (PDB ID: 3C92) as a starting template. The model was rigid-body fitted in UCSF ChimeraX (v1.6.1)^41^, manually adjusted in Coot^42^, and refined using phenix.real_space_refine^43^. Model statistics were generated in Phenix and are summarized in Supplementary Table 1. Figures were prepared in ChimeraX^41^.

### Intact Protein Analysis via MALDI-TOF Mass Spectrometry

Intact protein analysis was performed at the USC Alfred E. Mann Multi-Omics Mass Spectrometry Core. Protein samples were stored at −80 °C and then thawed on ice before analysis. Each sample was diluted 1:1 in a MALDI matrix solution composed of 15 mg/mL sinapinic acid, 70% acetonitrile, and 0.1% trifluoroacetic acid. A 2 µL aliquot of this mixture was spotted onto a Bruker MTP 384 Target Plate Ground Steel, and the samples were dried under nitrogen gas to promote evaporation and crystallization.

The analysis was conducted using the Rapiflex TissueTyper MALDI-TOF mass spectrometer (Bruker Daltonik, Bremen, Germany), equipped with a smartbeam laser (Nd355 nm) and operated in linear positive mode to detect [M+H] species. An optimized acquisition method was employed to identify proteins across a 5 – 60 kDa mass range. Instrument calibration was performed just prior to each analysis using appropriate standards, including Insulin ([M+H]+ 5734.52 Da), Ubiquitin I ([M+H]+ 8565.76 Da), Cytochrome C ([M+H]+ 12360.97 Da, [M+2H]2+ 6180.99 Da), Myoglobin ([M+H]+ 16952.30 Da, [M+2H]2+ 8476.65 Da), and Bovine Albumin ([M+2H]2+ 33216 Da, [M+H]+ 66431 Da).

Peak areas from the raw mass spectrometry data were integrated and extracted using the FlexAnalysis software (Bruker Daltonik, Bremen, Germany). Data smoothing and background subtraction was applied to reduce spectral noise and enhance peak resolution, facilitating more accurate quantification.

Pairwise protein sequence alignments were performed using LALIGN through the EMBL-EBI Job Dispatcher.^44^ The *T. acidophilum* proteasome α- and β-subunit sequences were aligned individually against each of the seven canonical human α (PSMA1–PSMA7) and β (PSMB1–PSMB7) proteasome subunit sequences, respectively. Sequence identity, sequence similarity, and alignment overlap were recorded from the highest-scoring local alignment for each comparison, presented in Supplementary Figure 3.

## Notes

### Competing Interest Statement

The authors have declared no competing interest.

