## Supplemental Data for "Tau Fibrils Sequester and Stall Proteasomes in a Rescuable State"

6 Correspondence: pseidler@usc.edu; Tel.: +1-323-442-2574

**Supplementary Table 1. Cryo-EM data collection, refinement and validation statistics.**

| | 20S-Tau complex<br>(PDB ID) | 20S-Tau complex | 20S control<br>(PDB ID) |
|---|---|---|---|
| **Data collection and processing** | | | |
| Magnification | 190,000 | 190,000 | 190,000 |
| Voltage (kV) | 200 | 200 | 200 |
| Electron exposure ($e^{-}/Å^2$) | 50 | 50 | 50 |
| Defocus range (μm) | -0.8 to -1.8 | -0.8 to -1.8 | -0.8 to -1.8 |
| Pixel size (Å) | 0.73 | 0.73 | 0.73 |
| Symmetry imposed | D7 | C1 | D7 |
| Initial particle images (no.) | 29,025 | 113,919 | 155,989 |
| Final particle images (no.) | 17,406 | 104,569 | 80,788 |
| Map resolution (Å)<br>FSC threshold | 2.64<br>0.143 | 4.30<br>0.143 | 2.74<br>0.143 |
| **Refinement** | | | |
| Model resolution (Å)<br>FSC threshold | 3.2<br>0.143 | N/A | 2.73<br>0.143 |
| Model resolution (Å)<br>FSC threshold | 3.2<br>0.143 | N/A | 2.73<br>0.143 |
| **Model composition**<br>Non-hydrogen atoms<br>Protein residues | <br>46,995<br>6,146 | N/A | <br>46,643<br>5,950 |
| *B* factors ($Å^2$)<br>Protein<br>Water | <br>118.0<br>113.4 | N/A | <br>49.0<br>44.0 |
| **r.m.s. deviations**<br>Bond lengths (Å)<br>Bond angles (°) | <br>0.004<br>0.589 | N/A | <br>0.003<br>0.599 |
| **Validation**<br>MolProbity score<br>Clash score<br>Poor rotamers (%) | <br>2.31<br>5.80<br>3.35 | N/A | <br>1.83<br>4.78<br>3.46 |
| **Ramachandran plot**<br>Favored (%)<br>Allowed (%)<br>Disallowed (%) | <br>95.94<br>4.04<br>0.02 | N/A | <br>96.98<br>3.02<br>0.00 |

### Supplementary Figures

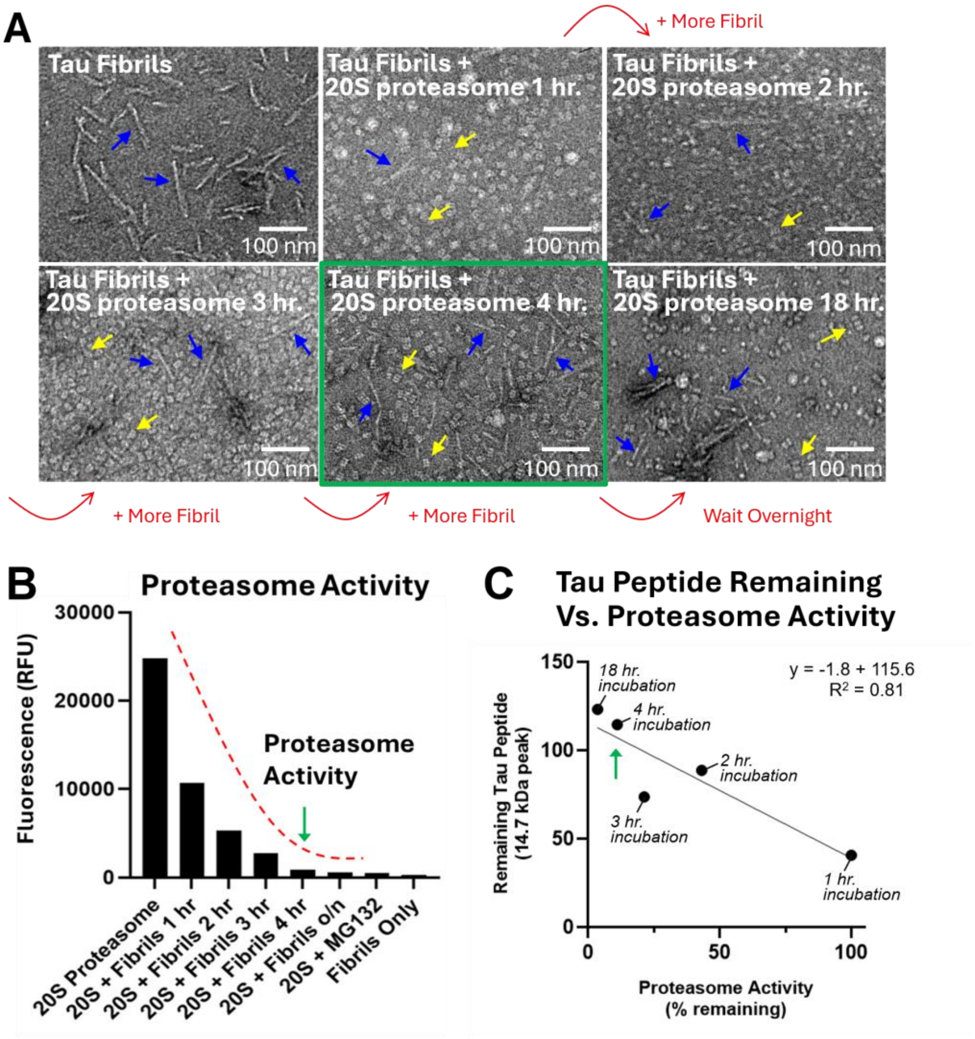

**Supplementary Figure 1.** Recombinant tau fibrils inhibit activity of 20S proteasome specimens used for CryoEM studies. (A) Negative-stain EM of recombinant tau fibrils or fibrils added to Thermoplasma acidophilum 20S proteasome with incubation times, as labeled. Red arrows demonstrate the progression in fibril load with successive addition of fibril at each 1 hr time point. Although fibrils are initially processed after the first 1 hr incubation, subsequent addition of fibril and 1 hr incubation leads to incrementally less fibril processing and increasing residual fibril load. (B) Proteasome activity measurements determined by fluorescence intensity measures using Suc-LLVY-AMC proteasome substrate and matched specimens from a. (C) A scatter plot showing an inverse linear relationship between the remaining intact Tau peptide (14.7 kDa), measured by MALDI-TOF mass spectrometry, and proteasome activity (% remaining), as quantified in Figure b. The boxed image in A and green arrows in B and C show values for the specimen used for CryoEM data collection presented in the main text.

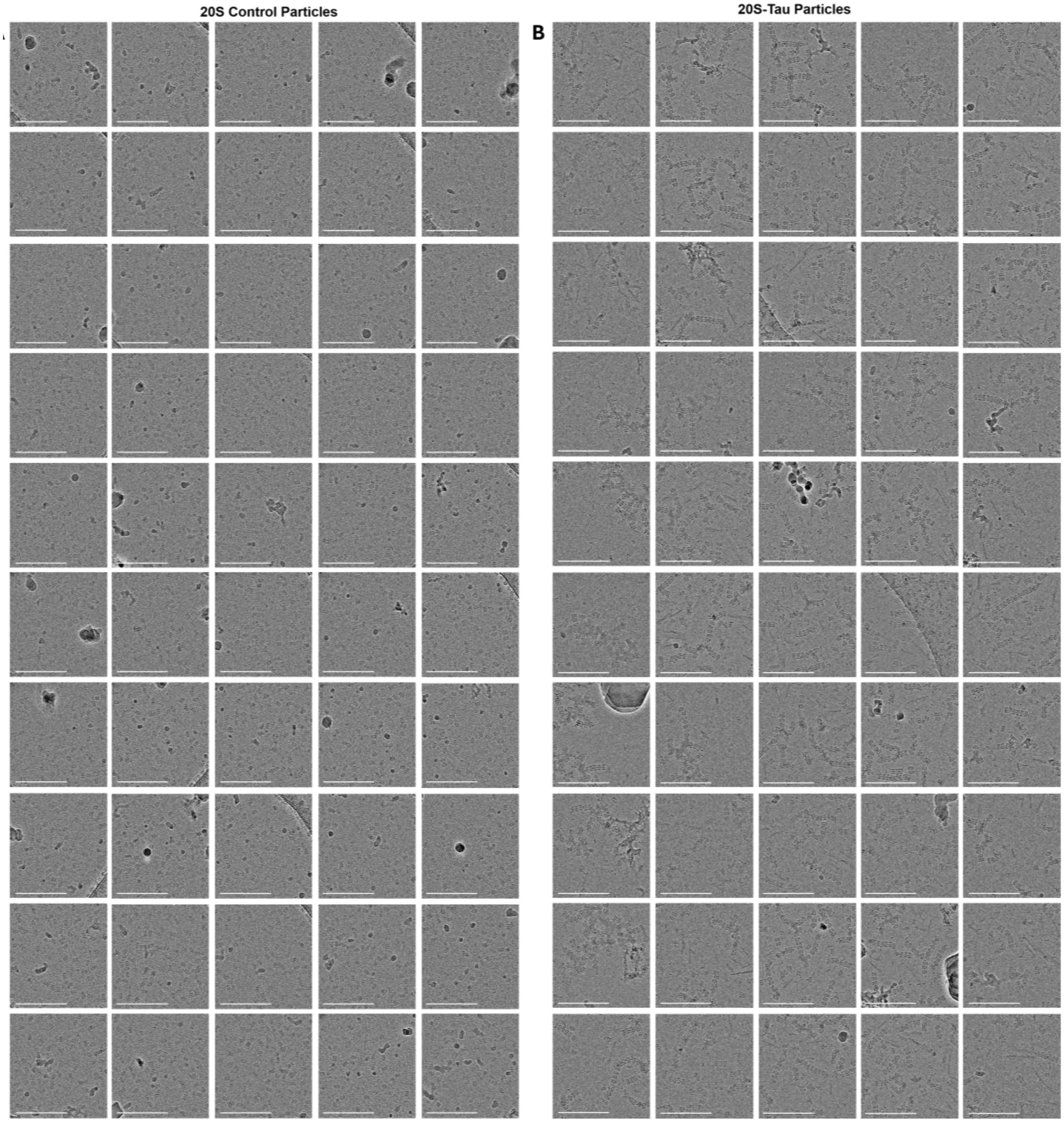

**Supplementary Figure 2.** Individual CryoEM micrographs from control 20S and 20S + tau fibrils datasets (N=50 images each). (A) Control 20S particles are randomly distributed. (B) 20S particles incubated with tau fibril form filamentous arrays. Scalebar = 6.75 nm.

#### T. Acidophilum and Human

##### α-subunit alignment

```
>>PSMA1                                                   (263 aa)
 Waterman-Eggert score: 456;  141.0 bits; E(1) <  2.3e-38
34.3% identity (70.0% similar) in 230 aa overlap (8-233:6-233)

        10        20        30        40        50        60
T      YDRAITVFSPDGRLFQVEYAREAVKKGSTALGMKFANGVILISDKKIRSRLIEQNSLEKI
       ::  .::.::.::. :.::: ::::.::...:.:  . ..:.. :. .:.:  ..  .::
PSMA1  YDNDVTVWSPQGRIHQIEYAMEAVKQGSATVGLKSKTHAVLVALKRAQSELAAHQ--KKI
          10        20        30        40        50        60

        70        80        90       100       110       120
T      QLIDDYVAAVTSGLVADARVLVDFARISAQQEKVTYGSLVNIENLVKRVADQMQQYTQYG
         .:....   .::.::::.: .: :    . . ..   . .  ::. .... :  ::
PSMA1  LHVDNHIGISIAGLTADARLLCNFMRQECLDSRFVFDRPLPVSRLVSLIGSKTQIPTQRY
            70        80        90       100       110       120

       130       140       150       160       170       180
T      GVRPYGVSLIFAGIDQIGPRLFDCDPAGTINEYKATAIGAGKDAVVSYLEREYKENL--S
       : :::::.:..:: :..::..:.  :...  . .: .::: .... .::::...: .  .
PSMA1  GRRPYGVGLLIAGYDDMGPHIFQTCPSANYFDCRAMSIGARSQSARTYLERHMSEFMECN
           130       140       150       160       170       180

         190       200       210         220       230
T      EKEAVTLGIKALKSSLEEGGELKAPEIASITVGS--KYRIYDQEEVKKFL
        .: :  :..::. .:    .: . ...   ::.  .. :::...:. ::
PSMA1  LNELVKHGLRALRETLPAEQDLTTKNVSIGIVGKDLEFTIYDDDDVSPFL
           190       200       210       220       230
```

```
>>PSMA2                                                   (234 aa)
 Waterman-Eggert score: 514;  158.9 bits; E(1) <  8.1e-44
39.7% identity (68.5% similar) in 232 aa overlap (3-233:1-230)

             10        20        30        40        50        60
T      QGQMAYDRAITVFSPDGRLFQVEYAREAVKKGSTALGMKFANGVILISDKKIRSRLIEQN
       ... .:. ..:.:::.:.: :.:::  ::  :. ..:.: ::::.: ..:: .: : ..
PSMA2  MAERGYSFSLTTFSPSGKLVQIEYALAAVAGGAPSVGIKAANGVVLATEKKQKSILYDER
               10        20        30        40        50        60

             70        80        90       100       110       120
T      SLEKIQLIDDYVAAVTSGLVADARVLVDFARISAQQEKVTYGSLVNIENLVKRVADQMQQ
       :..:.. :  ... : ::.  : ::::  ::  :::  ..:   .   .::.:::. ::.
PSMA2  SVHKVEPITKHIGLVYSGMGPDYRVLVHRARKLAQQYYLVYQEPIPTAQLVQRVASVMQE
               70        80        90       100       110       120

            130       140       150       160       170       180
T      YTQYGGVRPYGVSLIFAGIDQIGPRLFDCDPAGTINEYKATAIGAGKDAVVSYLEREYKE
       ::: :::::.::::.. : ..  : ::. ::.:.   .::::.: .     ..::..:.:
PSMA2  YTQSGGVRPFGVSLLICGWNEGRPYLFQSDPSGAYFAWKATAMGKNYVNGKTFLEKRYNE
              130       140       150       160       170       180

            190       200       210        220       230
T      NLSEKEAVTLGIKALKSSLEEGGELKAPEI-ASITVGSKYRIYDQEEVKKFL
       .:  ..:.  .: .:: :.:  :..   .: ..:   . .:     ::: .:
PSMA2  DLELEDAIHTAILTLKESFE--GQMTEDNIEVGICNEAGFRRLTPTEVKDYL
              190       200         210       220       230
```

```
>>PSMA3                                                   (255 aa)
 Waterman-Eggert score: 398;  109.3 bits; E(1) <  7.7e-29
34.6% identity (73.3% similar) in 191 aa overlap (1-190:1-191)

               10        20        30        40        50        60
T      MQQGQMAYDRAITVFSPDGRLFQVEYAREAVKKGSTALGMKFANGVILISDKKIRSRLIE
       :..   .:: . ..::::::.:::::: .::...:::.:..  .::..  .: . :.: :
PSMA3  MSSIGTGYDLSASTFSPDGRVFQVEYAMKAVENSSTAIGIRCKDGVVFGVEKLVLSKLYE
               10        20        30        40        50        60

               70        80        90       100       110       120
T      QNSLEKIQLIDDYVAAVTSGLVADARVLVDFARISAQQEKVTYGSLVNIENLVKRVADQM
       ..: ...  .: .:. ...::.:::: :.:.::  :.. . ..:  . ...:. :::  .
PSMA3  EGSNKRLFNVDRHVGMAVAGLLADARSLADIAREEASNFRSNFGYNIPLKHLADRVAMYV
               70        80        90       100       110       120

              130       140        150       160       170
T      QQYTQYGGVRPYGVSLIFAGID-QIGPRLFDCDPAGTINEYKATAIGAGKDAVVSYLERE
       . :: :..:::.: :..... . . : .:.  ::.:.   : . ::: ...:. . .:.
PSMA3  HAYTLYSAVRPFGCSFMLGSYSVNDGAQLYMIDPSGVSYGYWGCAIGKARQAAKTEIEKL
              130       140       150       160       170       180

     180       190
T      YKENLSEKEAV
         .... .. :
PSMA3  QMKEMTCRDIV
              190
```

```
>>PSMA4                                                   (261 aa)
 Waterman-Eggert score: 459;  132.2 bits; E(1) <  9.6e-36
37.2% identity (70.9% similar) in 234 aa overlap (8-233:5-237)

        10        20        30        40        50        60
T      YDRAITVFSPDGRLFQVEYAREAVKKGSTALGMKFANGVILISDKKIRSRLIEQNSL-EK
       ::   :.:::.:::.::::: ::. ...: ::.   .::.: ....   .:...  . ::
PSMA4  YDSRTTIFSPEGRLYQVEYAMEAIGHAGTCLGILANDGVLLAAERRNIHKLLDEVFFSEK
           10        20        30        40        50        60

         70        80        90       100       110       120
T      IQLIDDYVAAVTSGLVADARVLVDFARISAQQEKVTYGSLVNIENLVKRVADQMQQYTQY
       :  ... .:  ..:...:: ::..  :. ::.  . :   .  :.::  . :  : :::.
PSMA4  IYKLNEDMACSVAGITSDANVLTNELRLIAQRYLLQYQEPIPCEQLVTALCDIKQAYTQF
           70        80        90       100       110       120

        130       140        150       160       170       180
T      GGVRPYGVSLIFAGIDQ-IGPRLFDCDPAGTINEYKATAIGAGKDAVVSYLEREYKEN-L
       :: ::.::::.. : :.  : .:.. ::.:. . .::: :: .. :.::.:...:::. .
PSMA4  GGKRPFGVSLLYIGWDKHYGFQLYQSDPSGNYGGWKATCIGNNSAAAVSMLKQDYKEGEM
          130       140       150       160       170       180

          190       200       210         220         230
T      SEKEAVTLGIKALKSSLEEGGELKAP--EIASITV---GSKYRIYDQEEVKKFL
       . : :..:.::.:..... . .:.:   :::..:     .  :.  :.::....
PSMA4  TLKSALALAIKVLNKTMDVS-KLSAEKVEIATLTRENGKTVIRVLKQKEVEQLI
          190       200        210       220       230
```

##### β-subunit alignment

```
>>PSMB1                                                   (241 aa)
 Waterman-Eggert score: 250;  74.5 bits; E(1) <  1.8e-18
25.5% identity (65.1% similar) in 192 aa overlap (2-181:39-229)

              10        20        30        40        50        60
T      TTVGITLKDAVIMATERRVTMENFIMH-KNGKKLFQIDTYTGMTIAGLVGDAQVLVRYMK
       : ..:. .: .:.:.. :.. :.: .: ... : ...   : .  .:. ::  .:.. ..
PSMB1  TILAIAGEDFAIVASDTRLS-EGFSIHTRDSPKCYKLTDKTVIGCSGFHGDCLTLTKIIE
       40        50         60        70        80        90

               70        80        90       100         110
T      AELELYRLQRRVNMPIEAVATLLSNMLNQVKYMPYMVQLLVGGIDTAPH--VFSIDAAGG
       :.:..:. .    :   :.:..::..: . ...::.:  ..::.:   .  :.:.: .:.
PSMB1  ARLKMYKHSNNKAMTTGAIAAMLSTILYSRRFFPYYVYNIIGGLDEEGKGAVYSFDPVGS
       100       110       120       130       140       150

      120       130       140                150       160
T      SVEDIYASTGSGSPFVYGVLESQYSEK---------MTVDEGVDLVIRAISAAKQRDSAS
         .: . . ::.: ..  .:..: . :         ...:... ::  .. .: .::  .
PSMB1  YQRDSFKAGGSASAMLQPLLDNQVGFKNMQNVEHVPLSLDRAMRLVKDVFISAAERDVYT
       160       170       180       190       200       210

     170       180
T      GGMIDVAVITRK
       :  . . ..:..
PSMB1  GDALRICIVTKE
       220
```

```
>>PSMB2                                                   (201 aa)
 Waterman-Eggert score: 181;  55.4 bits; E(1) <  8.8e-13
21.1% identity (61.4% similar) in 166 aa overlap (4-165:5-170)

            10        20        30        40        50        60
T      VGITLKDAVIMATERRVTMENFIMHKNGKKLFQIDTYTGMTIAGLVGDAQVLVRYMKAEL
       .::   : :..:..: .. .   :. .  :.:...    .  .: .::.  ...:.. ..
PSMB2  IGIQGPDYVLVASDRVAASNIVQMKDDHDKMFKMSEKILLLCVGEAGDTVQFAEYIQKNV
           10        20        30        40        50        60

            70        80        90         100         110
T      ELYRLQRRVNMPIEAVATLLSNMLNQV--KYMPYMVQLLVGGIDT--APHVFSIDAAGGS
       .::...   ..   :.:..    : .   .  :: :.::..: :   .: .. .:  ..
PSMB2  QLYKMRNGYELSPTAAANFTRRNLADCLRSRTPYHVNLLLAGYDEHEGPALYYMDYLAAL
           70        80        90       100       110       120

     120       130       140       150       160
T      VEDIYASTGSGSPFVYGVLESQYSEKMTVDEGVDLVIRAISAAKQR
       ..  .:. : :. .. ..:.  :.  .. ...:.:. . .   ..:
PSMB2  AKAPFAAHGYGAFLTLSILDRYYTPTISRERAVELLRKCLEELQKR
          130       140       150       160       170
```

```
>>PSMB3                                                   (205 aa)
 Waterman-Eggert score: 241;  71.2 bits; E(1) <  1.5e-17
25.0% identity (63.1% similar) in 176 aa overlap (9-180:17-192)

       10        20        30        40        50        60
T      KDAVIMATERRVTMENFIMHKNGKKLFQIDTYTGMTIAGLVGDAQVLVRYMKAELELYRL
       :. : .:..::  ..  ..  . .:.: .     . .:::. :.:.... .: .:.::.:
PSMB3  KNCVAIAADRRFGIQAQMVTTDFQKIFPMGDRLYIGLAGLATDVQTVAQRLKFRLNLYEL
         20        30        40        50        60        70

       70        80        90       100          110        120
T      QRRVNMPIEAVATLLSNMLNQVKYMPYMVQLLVGGIDTA---PHVFSIDAAGGS-VEDIY
       ..  ..   .. ....:.: . .. ::... ...:.:     : . :.:  :   : : .
PSMB3  KEGRQIKPYTLMSMVANLLYEKRFGPYYTEPVIAGLDPKTFKPFICSLDLIGCPMVTDDF
         80        90       100       110       120       130

          130       140       150       160       170       180
T      ASTGSGSPFVYGVLESQYSEKMTVDEGVDLVIRAISAAKQRDSASGGMIDVAVITR
       . .:. .  .::. :: .  .:  :.  . . .:.  : .::..::  . : .: .
PSMB3  VVSGTCAEQMYGMCESLWEPNMDPDHLFETISQAMLNAVDRDAVSGMGVIVHIIEK
        140       150       160       170       180       190
```

```
>>PSMB4                                                   (264 aa)
 Waterman-Eggert score: 132;  40.7 bits; E(1) <  3e-08
20.9% identity (55.1% similar) in 196 aa overlap (1-188:54-247)

               10        20        30        40        50
T      TTTVGITLKDAVIMATERRVTMENFIMHKNGKKLFQIDTYTGMTIAGLVGDAQVLVRYM-
       :...:. .. .:..:..   .. ..   .: ........ : .  .:  .: : : . .
PSMB4  TSVLGVKFEGGVVIAADMLGSYGSLARFRNISRIMRVNNSTMLGASGDYADFQYLKQVLG
            60        70        80        90       100       110

      60        70        80          90       100        110
T      KAELELYRLQRRVNMPIEAVATLLSNML--NQVKYMPYMVQLLVGGI-DTAPHVFSIDAA
       .  ..   :    ..  .:. . :.  .   . :. :    ...::  :    .  .:
PSMB4  QMVIDEELLGDGHSYSPRAIHSWLTRAMYSRRSKMNPLWNTMVIGGYADGESFLGYVDML
           120       130       140       150       160       170

        120       130           140       150       160       170
T      GGSVEDIYASTGSGS----PFVYGVLESQYSEKMTVDEGVDLVIRAISAAKQRDSASGGM
       : . :    .:: :.    :..  :::.:    ..  :. ::: : . .   ::. : .
PSMB4  GVAYEAPSLATGYGAYLAQPLLREVLEKQ--PVLSQTEARDLVERCMRVLYYRDARSYNR
           180       190       200         210       220       230

            180
T      IDVAVITRKDGYVQLP
       ...:..:.:   .. :
PSMB4  FQIATVTEKGVEIEGP
             240
```

#### T. Acidophilum and Human

##### α-subunit alignment

```
>>PSMA5                                                   (241 aa)
 Waterman-Eggert score: 564;  167.9 bits; E(1) <  1.6e-46
38.1% identity (74.5% similar) in 231 aa overlap (8-233:8-238)

        10        20        30        40        50        60
T      YDRAITVFSPDGRLFQVEYAREAVKKGSTALGMKFANGVILISDKKIRSRLIEQNSLEKI
       :::....:::.:::::::::: ::.: ::::.:.. ..:: :  .:.: : :.: .:.:::
PSMA5  YDRGVNTFSPEGRLFQVEYAIEAIKLGSTAIGIQTSEGVCLAVEKRITSPLMEPSSIEKI
        10        20        30        40        50        60

        70        80        90       100       110       120
T      QLIDDYVAAVTSGLVADARVLVDFARISAQQEKVTYGSLVNIENLVKRVADQMQQYTQYG
         :: ... . :::.:::..:.: ::. .:..  ::.  ...:.... :..   :. .
PSMA5  VEIDAHIGCAMSGLIADAKTLIDKARVETQNHWFTYNETMTVESVTQAVSNLALQFGEED
        70        80        90       100       110       120

            130       140       150       160       170       180
T      G-----VRPYGVSLIFAGIDQIGPRLFDCDPAGTINEYKATAIGAGKDAVVSYLEREYKE
       .      ::.::.:.:.:.:. ::.::  ::.::. .  : :::...... : :.. :..
PSMA5  ADPGAMSRPFGVALLFGGVDEKGPQLFHMDPSGTFVQCDARAIGSASEGAQSSLQEVYHK
       130       140       150       160       170       180

            190       200       210       220       230
T      NLSEKEAVTLGIKALKSSLEEGGELKAPEIASITVGSKYRIYDQEEVKKFL
       ... :::.  ..  ::. .::  .    :.:..  :....... .::... .
PSMA5  SMTLKEAIKSSLIILKQVMEEKLNATNIELATVQPGQNFHMFTKEELEEVI
       190       200       210       220       230
```

```
>>PSMA6                                                   (246 aa)
 Waterman-Eggert score: 462;  138.2 bits; E(1) <  1.5e-37
33.9% identity (68.2% similar) in 239 aa overlap (1-233:1-239)

                10        20        30         40        50
T      MQQGQMA-YDRAITVFSPDGRLFQVEYAREAVKKGS-TALGMKFANGVILISDKKIRSRL
       :..:. : .:: ::.:::.:::.::::: .:...:. :.....  . ......::. ..:
PSMA6  MSRGSSAGFDRHITIFSPEGRLYQVEYAFKAINQGGLTSVAVRGKDCAVIVTQKKVPDKL
               10        20        30        40        50        60

       60        70        80        90       100       110
T      IEQNSLEKIQLIDDYVAAVTSGLVADARVLVDFARISAQQEKVTYGSLVNIENLVKRVAD
       ...... ..  : . .. : .:..::.:  :. ::  : . :  ::  . .. : ::.::
PSMA6  LDSSTVTHLFKITENIGCVMTGMTADSRSQVQRARYEAANWKYKYGYEIPVDMLCKRIAD
               70        80        90       100       110       120

      120       130       140        150       160       170
T      QMQQYTQYGGVRPYGVSLIFAGIDQ-IGPRLFDCDPAGTINEYKATAIGAGKDAVVSYLE
         : ::: . .:: :  .:. :::.  ::... :::::    .:::: :. .   .:.::
PSMA6  ISQVYTQNAEMRPLGCCMILIGIDEEQGPQVYKCDPAGYYCGFKATAAGVKQTESTSFLE
              130       140       150       160       170       180

       180         190       200       210        220       230
T      REYKENL--SEKEAVTLGIKALKSSLEEGGELKAPEIASITV-GSKYRIYDQEEVKKFL
       .. :...  . ...:  .:  :.. :    . .  :.. .:: . :.::  . :.   :
PSMA6  KKVKKKFDWTFEQTVETAITCLSTVLSIDFKPSEIEVGVVTVENPKFRILTEAEIDAHL
              190       200       210       220       230
```

```
>>PSMA7                                                   (248 aa)
 Waterman-Eggert score: 577;  140.3 bits; E(1) <  1.4e-40
42.4% identity (73.2% similar) in 231 aa overlap (6-233:1-229)

          10        20        30        40        50        60
T      MAYDRAITVFSPDGRLFQVEYAREAVKKGSTALGMKFANGVILISDKKIRSRLIEQNSLE
       :.::::::::::::.:::::::.::::::::::.:..  . :.:  .::  ..: .. ...
PSMA7  MSYDRAITVFSPDGHLFQVEYAQEAVKKGSTAVGVRGRDIVVLGVEKKSVAKLQDERTVR
               10        20        30        40        50        60

          70        80        90       100       110       120
T      KIQLIDDYVAAVTSGLVADARVLVDFARISAQQEKVTYGSLVNIENLVKRVADQMQQYTQ
       ::  .:: :  . .::.::::.... ::.  :....:  . :..:. .. ... :.  :.:::
PSMA7  KICALDDNVCMAFAGLTADARIVINRARVECQSHRLTVEDPVTVEYITRYIASLKQRYTQ
               70        80        90       100       110       120

         130       140        150       160       170       180
T      YGGVRPYGVSLIFAGIDQIG-PRLFDCDPAGTINEYKATAIGAGKDAVVSYLEREYKENL
        .: ::.:.: ...:.:  : :::.. ::.:: . .::.::: :  .:  .::..: ..
PSMA7  SNGRRPFGISALIVGFDFDGTPRLYQTDPSGTYHAWKANAIGRGAKSVREFLEKNYTDEA
              130       140       150       160       170       180

          190         200       210       220       230
T      SEKEAVT--LGIKALKSSLEEGGELKAPEIASITVGSKYRIYDQEEVKKFL
        : . .:  : ::::   .. ::  :  :.: .   .. .: . ::..:..
PSMA7  IETDDLTIKLVIKALLEVVQSGG--KNIELAVMRRDQSLKILNPEEIEKYV
              190       200         210       220
```

##### β-subunit alignment

```
>>PSMB5                                                   (263 aa)
 Waterman-Eggert score: 346;  100.0 bits; E(1) <  4.1e-26
30.6% identity (65.3% similar) in 193 aa overlap (1-192:60-251)

               10        20        30        40        50        60
T      TTTVGITLKDAVIMATERRVTMENFIMHKNGKKLFQIDTYTGMTIAGLVGDAQVLVRYMK
       :::... .. .::.:.. :.:   .:  .. ::...:. :   :.:: ..: .   : .
PSMB5  TTTLAFKFRHGVIVAADSRATAGAYIASQTVKKVIEINPYLLGTMAGGAADCSFWERLLA
      60        70        80        90       100       110

               70        80        90       100        110
T      AELELYRLQRRVNMPIEAVATLLSNMLNQVKYMPYMVQLLVGGIDT-APHVFSIDAAGGS
        . ..:.:. .  . . :.. ::.::. : : :   .  .. : :  .: .. .:. :.
PSMB5  RQCRIYELRNKERISVAAASKLLANMVYQYKGMGLSMGTMICGWDKRGPGLYYVDSEGNR
     120       130       140       150       160       170

     120       130       140       150       160       170
T      VEDIYASTGSGSPFVYGVLESQYSEKMTVDEGVDLVIRAISAAKQRDSASGGMIDVAVIT
       .     :.:::: ..:::..  ::  . :... ::. ::: :  ::. ::: ...  .
PSMB5  ISGATFSVGSGSVYAYGVMDRGYSYDLEVEQAYDLARRAIYQATYRDAYSGGAVNLYHV-
     180       190       200       210       220       230

     180       190
T      RKDGYVQLPTDQI
       :.::.... .:..
PSMB5  REDGWIRVSSDNV
      240       250
```

```
>>PSMB6                                                   (239 aa)
 Waterman-Eggert score: 227;  66.5 bits; E(1) <  4.8e-16
26.4% identity (62.9% similar) in 197 aa overlap (1-192:35-228)

               10        20        30        40        50        60
T      TTTVGITLKDAVIMATERRVTMENFIMHKNGKKLFQIDTYTGMTIAGLVGDAQVLVRYMK
       :: ... .  .:..... :.:  ..: ..   ::  :        .: ..:.:...  .
PSMB6  TTIMAVQFDGGVVLGADSRTTTGSYIANRVTDKLTPIHDRIFCCRSGSAADTQAVADAVT
           40        50        60        70        80        90

               70          80        90       100         110
T      AELELYRLQRRVNMP--IEAVATLLSNMLNQVKYMPYMVQLLVGGIDTAP--HVFSIDAA
        .: .. ..  .: :  ....:.:...:  . .    :. ....: :     .:.:.  .
PSMB6  YQLGFHSIE--LNEPPLVHTAASLFKEMCYRYRE-DLMAGIIIAGWDPQEGGQVYSVPMG
          100         110       120        130       140       150

        120       130       140       150       160       170
T      GGSVEDIYASTGSGSPFVYGVLESQYSEKMTVDEGVDLVIRAISAAKQRDSASGGMIDVA
       :  :.. .:  :::: ..:: ... : : :: .: ....  :.. : .::..:::.: .:
PSMB6  GMMVRQSFAIGGSGSSYIYGYVDATYREGMTKEECLQFTANALALAMERDGSSGGVIRLA
             160       170       180       190       200       210

        180        190
T      VITRKDGYVQ-LPTDQI
       .:...    : :  :::
PSMB6  AIAESGVERQVLLGDQI
             220
```

```
>>PSMB7                                                   (277 aa)
 Waterman-Eggert score: 258;  78.0 bits; E(1) <  1.8e-19
28.2% identity (63.9% similar) in 202 aa overlap (1-200:44-243)

               10        20        30        40        50        60
T      TTTVGITLKDAVIMATERRVTMENFIMHKNGKKLFQIDTYTGMTIAGLVGDAQVLVRYMK
       :: .:.. ::....... :.:    .  :: .:.  :.       :: ..:... .. ..
PSMB7  TTIAGVVYKDGIVLGADTRATEGMVVADKNCSKIHFISPNIYCCGAGTAADTDMTTQLIS
            50        60        70        80        90       100

               70        80        90        100        110
T      AELELYRLQRRVNMPIEAVATLLSNMLNQVKYMPYM-VQLLVGGID-TAPHVFSIDAAGG
       ..:::. :.      . ..  .:..::   .:. :. . :..::.: :.::..::   :.
PSMB7  SNLELHSLSTGRLPRVVTANRMLKQML--FRYQGYIGAALVLGGVDVTGPHLYSIYPHGS
           110       120       130         140       150       160

      120       130       140       150       160       170
T      SVEDIYASTGSGSPFVYGVLESQYSEKMTVDEGVDLVIRAISAAKQRDSASGGMIDVAVI
       . .  :.. ::::  ...:.:...   :  .:. .:: .::.:.   : .:::. ::. ::
PSMB7  TDKLPYVTMGSGSLAAMAVFEDKFRPDMEEEEAKNLVSEAIAAGIFNDLGSGSNIDLCVI
             170       180       190       200       210       220

      180       190       200
T      TRKDGYVQLPTDQIESRIRKLG
       ...      :    ...  .::
PSMB7  SKNKLDFLRPYTVPNKKGTRLG
             230       240
```

| Human subunit | UniProt | Identity | Similarity | Alignment overlap | | | Identity | Similarity |
|---|---|---|---|---|---|---|---|---|
| α1 / PSMA1 | P25786 | 34.30% | 70.00% | 230 aa | | min | 33.90% | 68.20% |
| α2 / PSMA2 | P25787 | 39.70% | 68.50% | 232 aa | | max | 42.40% | 74.50% |
| α3 / PSMA3 | P25788 | 34.60% | 73.30% | 191 aa | | av | 37.17% | 71.23% |
| α4 / PSMA4 | P25789 | 37.20% | 70.90% | 234 aa | | | | |
| α5 / PSMA5 | P28066 | 38.10% | 74.50% | 231 aa | | | | |
| α6 / PSMA6 | P60900 | 33.90% | 68.20% | 239 aa | | | | |
| α7 / PSMA7 | O14818 | 42.40% | 73.20% | 231 aa | | | | |
| Human subunit | UniProt | Identity | Similarity | Alignment overlap | | | Identity | Similarity |
| β1 / PSMB1 | P20618 | 25.50% | 65.10% | 192 aa | | min | 20.90% | 55.10% |
| β2 / PSMB2 | P49721 | 21.10% | 61.40% | 166 aa | | max | 30.60% | 65.30% |
| β3 / PSMB3 | P49720 | 25.00% | 63.10% | 176 aa | | av | 25.39% | 62.40% |
| β4 / PSMB4 | P28070 | 20.90% | 55.10% | 196 aa | | | | |
| β5 / PSMB5 | P28074 | 30.60% | 65.30% | 193 aa | | | | |
| β6 / PSMB6 | P28072 | 26.40% | 62.90% | 197 aa | | | | |
| β7 / PSMB7 | Q99436 | 28.20% | 63.90% | 208 aa | | | | |

**Supplementary Figure 3.** Sequence alignment for T. acidophilum and human proteasome across α- and β-subunits.

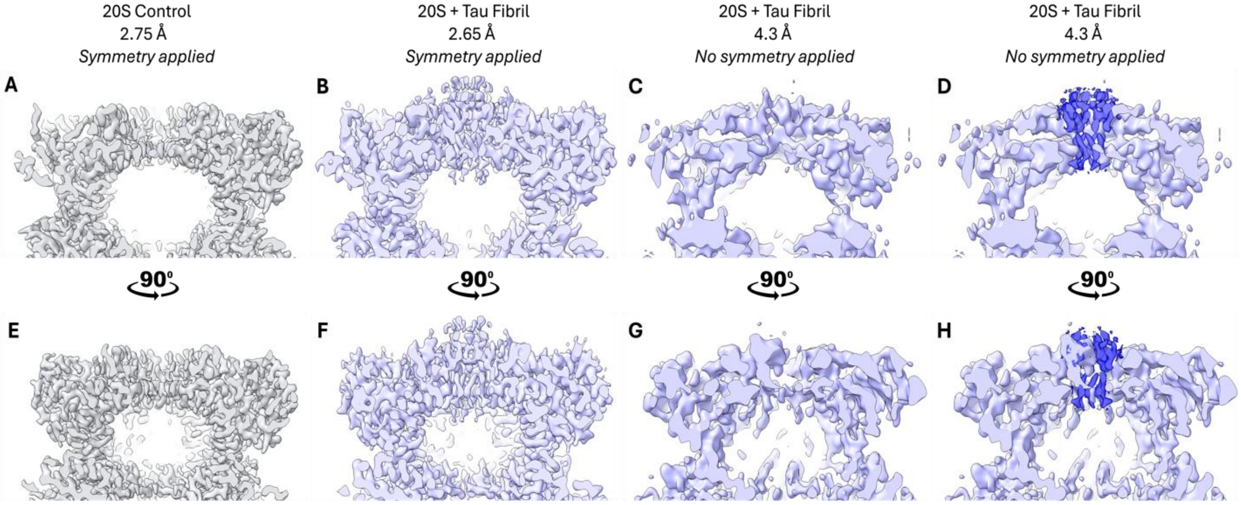

**Supplementary Figure 4. CryoEM maps of the 20S-tau complex with and without applying symmetry.** (A and E) 2.75 Å 20S control maps, symmetry applied. (B and F) 2.65 Å 20S-tau complex map shows extra density occupying the entire 20S entry pore when symmetry is applied. (C-D, G-H) 4.3 Å 20S-tau complex map shows that tau is occupying half of the entry pore when no symmetry is applied. Dark blue shows vacant space in the entry pore.

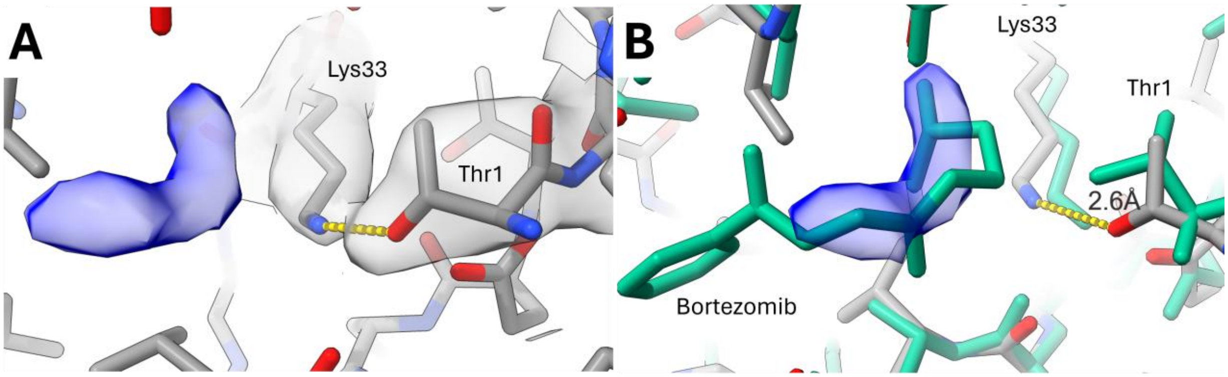

**Supplementary Figure 5. Extra density in 20S-tau CryoEM map overlays with binding site of chymotrypsin-like inhibitor Bortezomib.** (A) 20S-tau CryoEM map with unassigned density in proteolytic site colored in blue. (B) Alignment for 20S-tau model (grey) with Human 20S proteasome complex with Bortezomib (clipped view for simplicity) colored green.

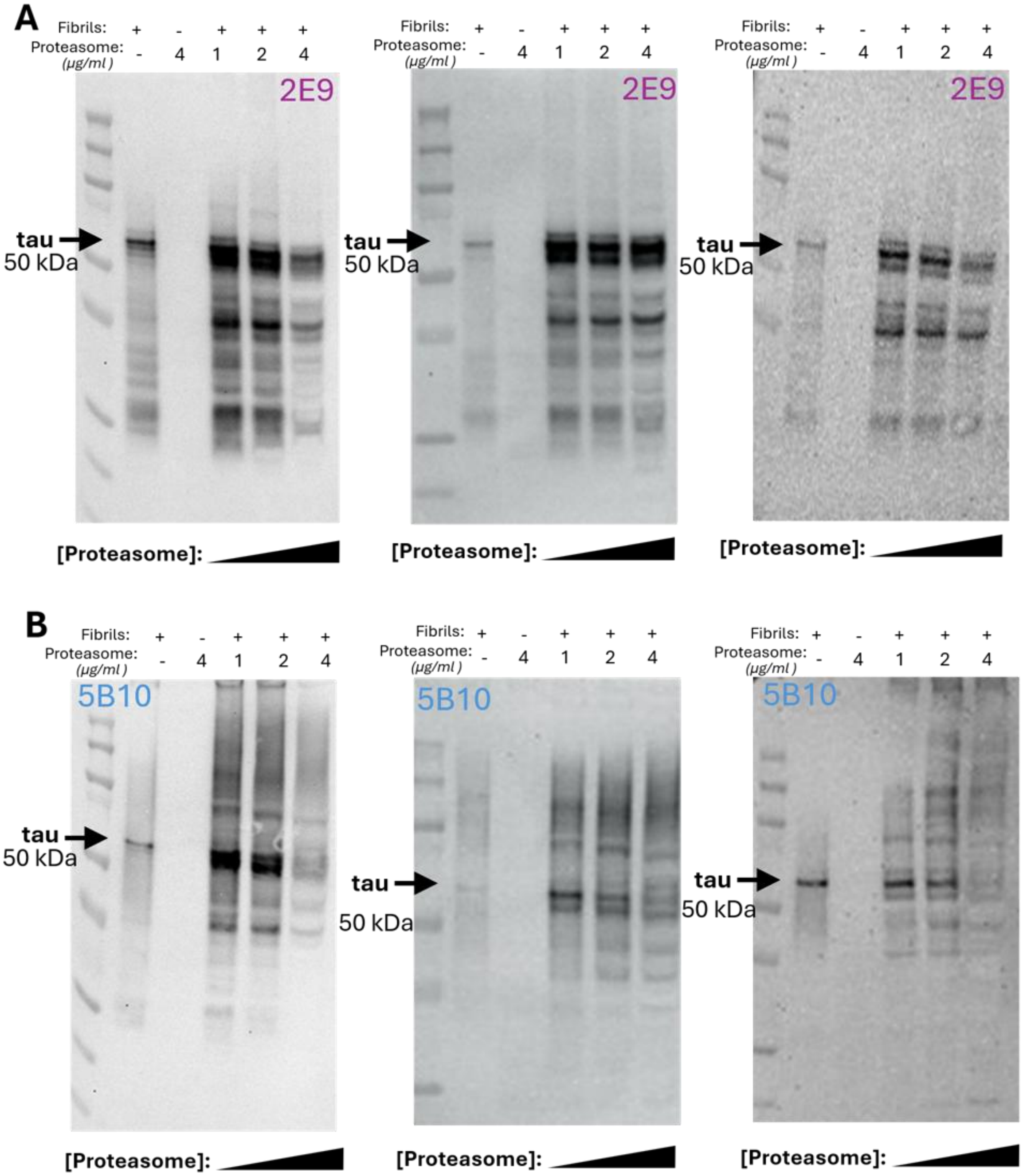

**Supplementary Figure 6. Proteasomes can *partially* degrade the tau core.** Western blot triplicates of core antibodies used for densitometry analysis for Fig. 4F. (A) 2E9 and (B) 5B10 antibodies were used.

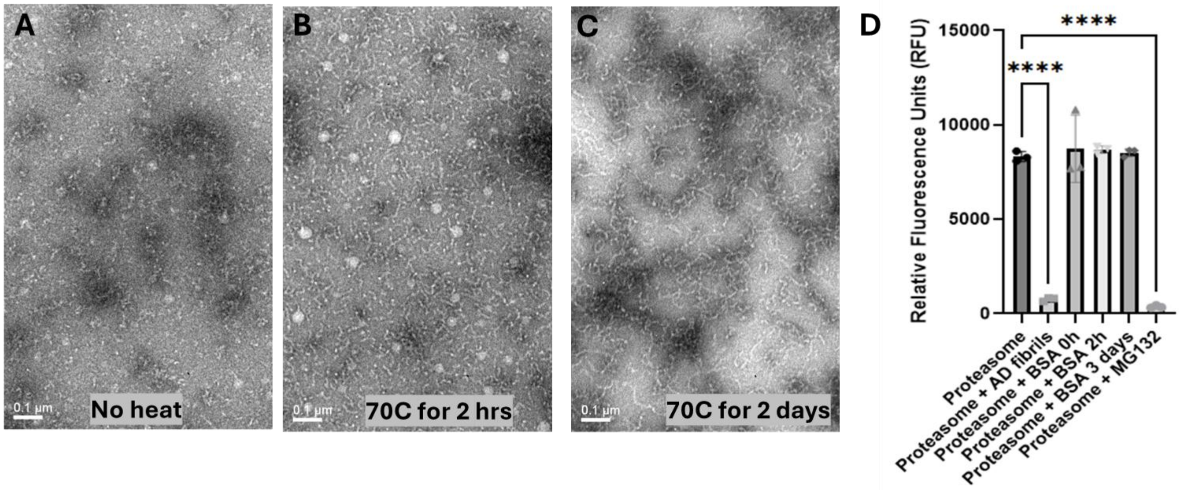

**Supplementary Figure 7. Effects of BSA fibrilization on proteasome activity.** (A) TEM of BSA without heating. No fibrils are evident. (B, C) Incubating BSA at 70 °C for 2 h (B) or 2 days (C) produces fibrils. (D) Proteasome activity, using the fluorogenic substrate suc-LLVY-AMC, shows BSA fibrils do not inhibit proteasome activity. MG132 and AD tau fibrils are shown as controls. Proteasome activity measured using 26S proteasome. P values: ****: <0.0001.

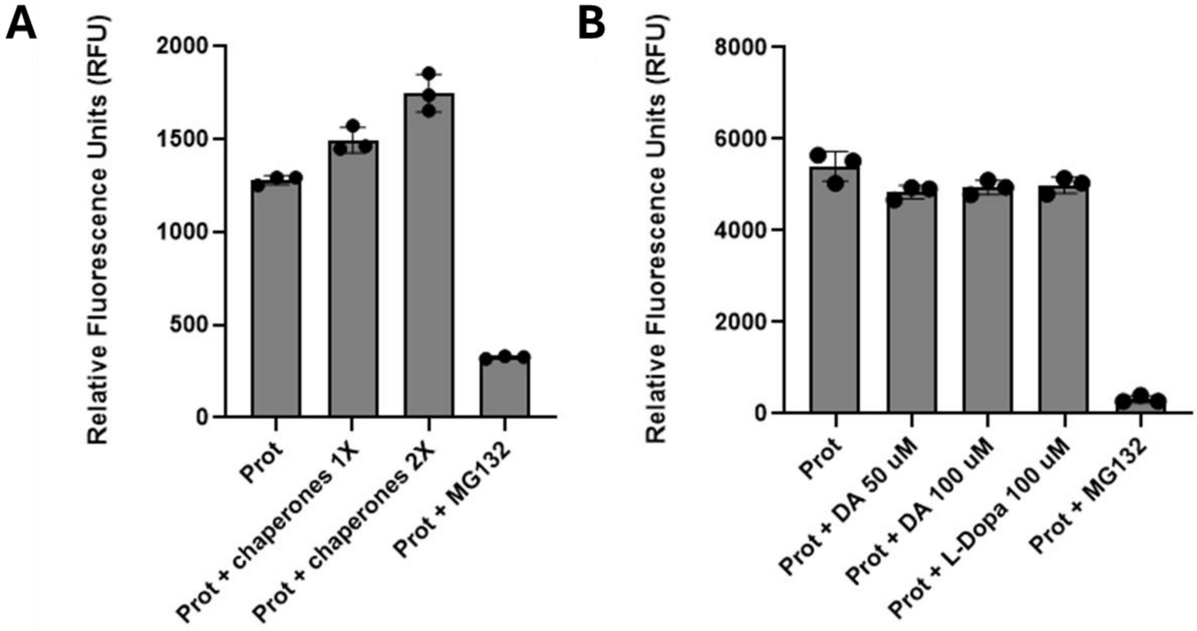

**Supplementary Figure 8.** Effects of small molecules and chaperones used for disaggregase experiments measuring proteasome activity using suc-LLVY-AMC. (A) Activity measure for 26S proteasome incubated with chaperones HSC70 (2.4 nM) and DNAJB1 (1.11 nM). (B) Same incubated with DA (50-100 uM) or L-DOPA (100 uM).
